# AP-4 delivers the lipid-handling membrane proteins SERINC1, SERINC3, and DAGLB to phagophore assembly sites

**DOI:** 10.64898/2026.12.09.772678

**Authors:** Adriana E. Golding, Zhaoxing Ran, Chad D. Williamson, Michal Jarnik, Tatyana Tenkova-Heuser, John Heuser, Juan S. Bonifacino

## Abstract

Autophagosome biogenesis requires coordinated lipid transfer and membrane remodeling at phagophore assembly sites (PAS). The lipid scramblase ATG9A contributes to these processes by mediating transbilayer equilibration of phospholipids delivered from the endoplasmic reticulum by the bridge-like lipid transporter ATG2. Adaptor protein 4 (AP-4) complex mediates export of ATG9A from the *trans*-Golgi network for transport to PAS, but whether AP-4 directs broader cargo delivery to these sites remains unknown. Exploiting the accumulation of stalled autophagic intermediates in ATG2-deficient cells, we show that several known AP-4 cargoes, including the lipid scramblases SERINC1 and SERINC3 and the diacylglycerol lipase DAGLB, accumulate at aberrant PAS in an AP-4-dependent manner. Furthermore, we show that SERINC1 and SERINC3 act redundantly to promote autophagic flux, whereas DAGLB restrains autophagy. Thus, AP-4 sorts not only ATG9A, but also additional lipid-handling enzymes that act during autophagosome formation and maturation, establishing a broader role for AP-4 in the regulation of autophagy.

## Introduction

Macroautophagy (hereafter “autophagy”) is a cellular process that sequesters cytoplasmic material (i.e., “cargo”) into double-membraned autophagosomes for lysosomal degradation and recycling.^1,2^ This process is essential for the clearance of damaged organelles and aggregated proteins, and for cell survival under stress. Accordingly, dysregulated autophagy is associated with various diseases, including neurodegenerative disorders and cancer.^1,3^

Autophagosome formation begins at phagophore assembly sites (PAS), where a cup-shaped phagophore develops in close association with the endoplasmic reticulum (ER), expands around cytoplasmic cargo, and eventually seals to form an autophagosome (Fig. 1a). The core autophagy proteins ATG2 and ATG9 cooperate to deliver phospholipids from the ER to support expansion of the phagophore membrane.^4^ Mammals express two ATG2 paralogs, ATG2A and ATG2B, which function redundantly as bridge-like transport proteins to mediate bulk flow of phospholipids from the ER to the phagophore membrane through a long hydrophobic groove.^5,6,7^ This transport is coupled to the activity of ATG9A, a ubiquitous multi-spanning membrane scramblase that equilibrates phospholipids delivered by ATG2A and ATG2B between the two leaflets of the expanding phagophore membrane^8,9,10,11^ (Fig. 1a). Consistent with these functions, combined loss of ATG2A and ATG2B, or depletion of ATG9A, arrests phagophore expansion and autophagosome formation.^7,12,13,14,15,16,17^ In ATG2-deficient cells, this arrest is accompanied by an accumulation of proteins involved in autophagosome biogenesis.

**Fig. 1:**
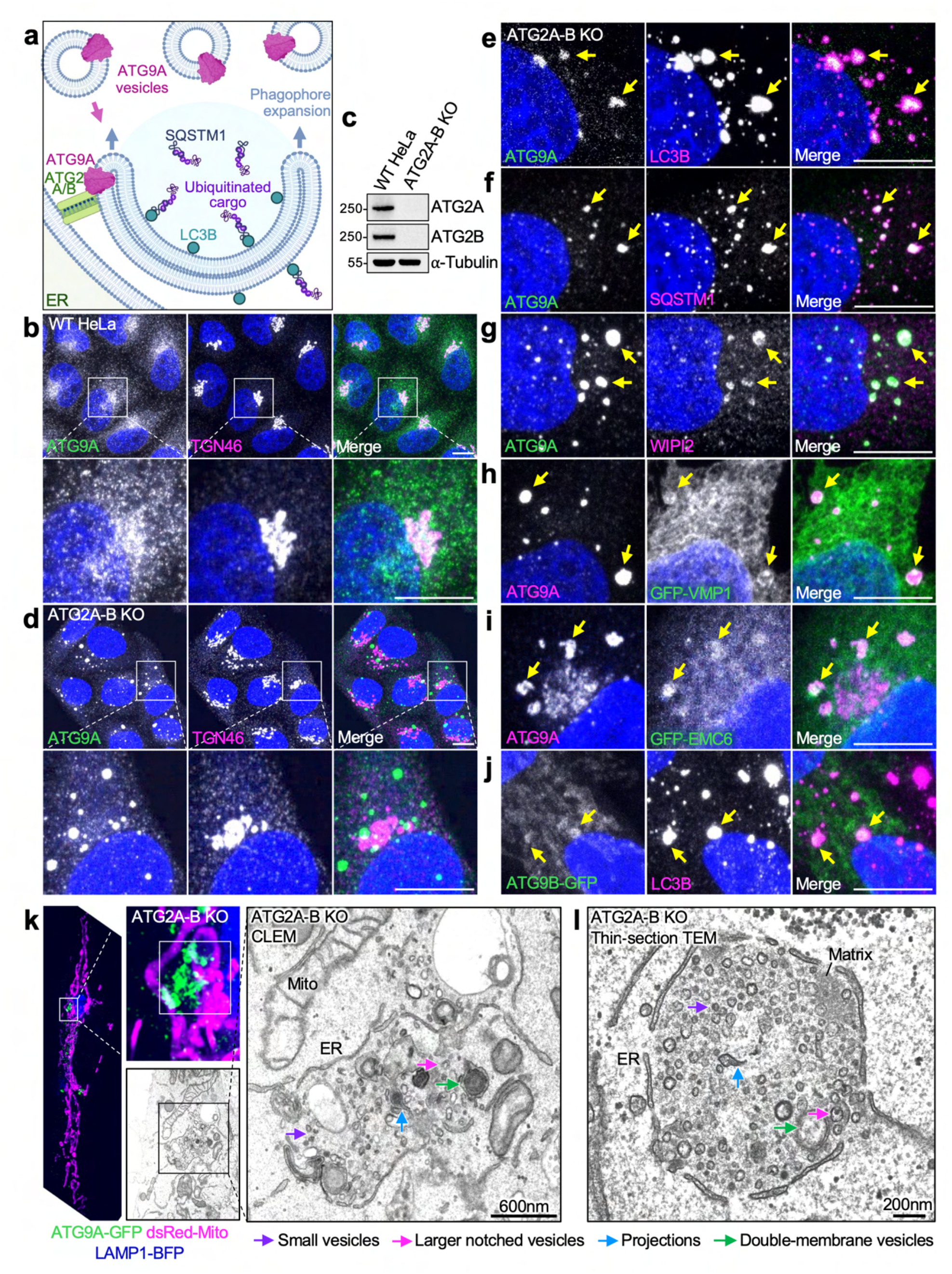
Autophagic machinery accumulates at aberrant phagophore assembly sites (PAS) in ATG2A-B-deficient cells. **a**, Schematic representation of a phagophore assembly site (PAS). ATG9A-containing vesicles are delivered to PAS adjacent to the endoplasmic reticulum (ER). ATG2A/B transfers phospholipids from the ER to the growing phagophore membrane, while ATG9A scrambles phospholipids between the two membrane leaflets to support phagophore expansion. LC3B is conjugated to phosphatidylethanolamine in the phagophore membrane and binds the autophagy receptor SQSTM1/p62, which recruits ubiquitinated cargo for sequestration. **b**, WT HeLa cells were fixed, permeabilized, and immunostained for endogenous ATG9A (green) and TGN46 (magenta). The bottom row shows magnified views of the boxed regions. **c**, SDS-PAGE and immunoblot analysis of WT and ATG2A-ATG2B double-knockout (ATG2A-B-KO) HeLa cells for endogenous ATG2A, ATG2B, and α-tubulin (loading control). Positions of molecular mass markers (in kDa) are indicated on the left. **d-g**, ATG2A-B-KO HeLa cells were fixed, permeabilized, and immunostained for endogenous ATG9A (green) together with TGN46 (d), LC3B (e), SQSTM1 (f), or WIPI2 (g) (magenta). **h-j**, ATG2A-B-KO HeLa cells were transiently transfected with plasmids encoding GFP-VMP1 (h), GFP-EMC6 (i), or ATG9B-GFP (j), fixed, permeabilized, and immunostained for endogenous ATG9A (h,i; magenta) or LC3B (j; magenta). GFP-tagged proteins are shown in green. In panels b and d-j, nuclei were stained with DAPI (blue), images were acquired by confocal fluorescence microscopy, and scale bars represent 10 μm. Colors refer to the merged images; individual protein channels are shown in grayscale. In panels e-j, yellow arrows indicate protein accumulation at aberrant PAS. **k**, Correlative light and electron microscopy (CLEM) of ATG2A-B-KO HeLa cells transiently expressing ATG9A-GFP (green), DsRed-Mito (magenta), and LAMP1-BFP (blue). Structured illumination microscopy (SIM) was combined with transmission electron microscopy (TEM) of 60-nm sections. Boxed regions indicate the areas shown at higher magnification. The TEM scale bar represents 600 nm. **l**, TEM of a 40-nm section of ATG2A-B-KO HeLa cells. The scale bar represents 200 nm. In panels k,l, arrows denote small vesicles (purple), larger notched vesicles (magenta), projections (blue), and double-membrane vesicles (green).

Another core component of the autophagy machinery is the ubiquitin-like ATG8 protein family, comprising three LC3 and three GABARAP paralogs in mammals. Cytosolic ATG8 proteins become anchored to the phagophore membrane by conjugation to phosphatidylethanolamine,^18,19^ where they participate in cargo recruitment and autophagosome biogenesis^20,21,22^ (Fig. 1a).

In addition to the core autophagy machinery, a diverse array of regulatory and accessory factors modulates autophagic activity and autophagosome fate. One such factor is the adaptor protein 4 (AP-4) complex,^23,24,25^ which mediates export of ATG9A from the *trans*-Golgi network (TGN) in small vesicles.^26,27,28,29,30,31^ AP-4 is composed of four subunits, ε, β4, μ4 and σ4,^23,24^ and is recruited to the TGN through its interaction with the small GTPase ARF1.^32^ The μ4 subunit of AP-4 specifically recognizes a tyrosine-based sorting signal (YQRLE) in the *N*-terminal tail of ATG9A,^26^ leading to ATG9A concentration at AP-4-coated domains of the TGN membrane.

Depletion of any AP-4 subunit causes ATG9A retention at the TGN.^26,27,28,29,30,31^ This is associated with autophagic defects, including reduced clearance of protein aggregates from axons. Pathogenic variants in genes encoding AP-4 subunits cause a complicated form of hereditary spastic paraplegia (HSP)^33,34,35^ with similarities to congenital disorders of autophagy.^36^

Although ATG9A is the best-characterized AP-4 cargo, several other transmembrane proteins have been reported to undergo AP-4-dependent sorting or to depend on AP-4 for their intracellular localization^28,31,37,38,39,40,41,42,43,44,45,46,47^ (Extended Data Table 1). While some of these cargoes undergo AP-4-dependent transport to endosomes or specialized domains of the plasma membrane, the destinations of others remain poorly understood. We hypothesized that at least some of these cargoes might, like ATG9A, be delivered from the TGN to PAS and participate in autophagy.

To test this hypothesis, we exploited the accumulation of autophagy proteins at aberrant PAS formed upon loss of ATG2A and ATG2B. Using this approach, we found that a specific subset of AP-4 cargoes, including the scramblases SERINC1 and SERINC3,^28^ the diacylglycerol lipase DAGLB,^45^ and the angiotensin II type 1 receptor-associated protein ATRAP,^31^ accumulates at aberrant PAS in an AP-4-dependent manner. Functional analyses further revealed that SERINC1 and SERINC3 act redundantly to promote autophagic flux, whereas DAGLB negatively regulates autophagy. In contrast, these analyses did not provide evidence for a role of ATRAP in autophagy under the conditions tested. Together, these findings reveal a broader role for AP-4-mediated membrane trafficking in the autophagic pathway and identify previously unrecognized regulators of autophagy.

## Results

### Autophagy machinery components accumulate at aberrant phagophore assembly sites in ATG2-deficient cells

Previous studies have shown that loss of both ATG2A and ATG2B leads to the accumulation of ATG9A-containing vesicles and other components of the autophagy machinery at aberrant PAS.^7,12,13,14,15,16^ We hypothesized that this phenomenon could be exploited to identify novel regulators of autophagy. To this end, we first characterized these aberrant structures in the HeLa cell line used in our studies. In WT cells, endogenous ATG9A exhibited a steady-state localization to the TGN (marked by TGN46)^48^ and to cytoplasmic puncta characteristic of PAS^49^ (Fig. 1b). Double knockout (KO) of ATG2A and ATG2B (i.e., ATG2A-B KO) (Fig. 1c) resulted in redistribution of ATG9A from the TGN to large cytoplasmic puncta (Fig. 1d). These puncta contained other endogenous components of the autophagy machinery, including LC3B^50^ (Fig. 1e), SQSTM1/p62^20^ (Fig. 1f), and WIPI2^51^ (Fig. 1g). They were also associated with structures containing GFP-tagged forms of the ER transmembrane proteins VMP1 (Fig. 1h) and EMC6 (Fig. 1i), which were previously shown to be present at ER-phagophore contact sites.^52,53^ In addition, GFP-tagged ATG9B, a structural and functional paralog of ATG9A most highly expressed in the placenta and neuroendocrine cells,^54,55^ also accumulated in these puncta (Fig. 1j). Collectively, these findings demonstrated that proteins involved in different aspects of phagophore biogenesis accumulate at aberrant PAS formed in ATG2A-B-KO HeLa cells.

To visualize the ultrastructure of these puncta, we performed correlative light and electron microscopy (CLEM) in ATG2A-B-KO HeLa cells transiently coexpressing ATG9A-GFP, the mitochondrial marker DsRed-Mito, and the endolysosomal marker LAMP1-BFP. The latter two markers served as registration landmarks for correlating the fluorescence and electron microscopy (EM) datasets. ATG9A-GFP-positive puncta were first localized by structured illumination microscopy (SIM) and subsequently examined by transmission EM (TEM) (Fig. 1k). Structures with similar morphology were also readily identifiable by conventional thin-section TEM owing to their large size and distinctive appearance (Fig. 1l, Extended Data Fig. 1a,b). Both approaches revealed clusters of small vesicles resembling ATG9-containing carriers, interspersed with larger notched vesicles, vesicles bearing finger-like projections, and occasional double-membrane structures consistent with stalled autophagic intermediates (Fig. 1k,l, Extended Data Fig. 1a,b). The vesicular profiles were embedded in an electron-dense matrix, likely comprising SQSTM1 and other autophagy receptors associated with ubiquitinated cargo, and the clusters were surrounded by closely apposed ER cisternae (Fig. 1k,l, Extended Data Fig. 1a,b). This ultrastructural organization is consistent with previous observations in other cell types.^13,14,16^

Together, these observations support a model in which impaired ATG2-dependent phospholipid transfer to nascent phagophores causes ATG9A-containing vesicles to accumulate at aberrant PAS, impairing ATG9A recycling, and contributing to its depletion from the TGN.

### ATG9A is not required for the formation of aberrant phagophore assembly sites in ATG2-deficient cells

ATG9A vesicles have been proposed to act as seeds for phagophore assembly, either by coalescing to form a nascent membrane structure or by serving as initial acceptors of phospholipids transferred by ATG2.^16,56,57,58^ To determine whether ATG9A is required for the persistence of aberrant PAS in ATG2A-B-KO cells, we depleted ATG9A by a three-day siRNA-mediated knockdown (KD). ATG9A depletion was virtually complete, as confirmed by both immunoblotting (Fig. 2a) and immunofluorescence microscopy (Fig. 2b). Despite the loss of ATG9A, both LC3B and SQSTM1 continued to accumulate in large cytoplasmic puncta (Fig. 2b,c), indicating that ATG9A is dispensable for the formation of aberrant PAS in ATG2A-B-KO cells.

**Fig. 2:**
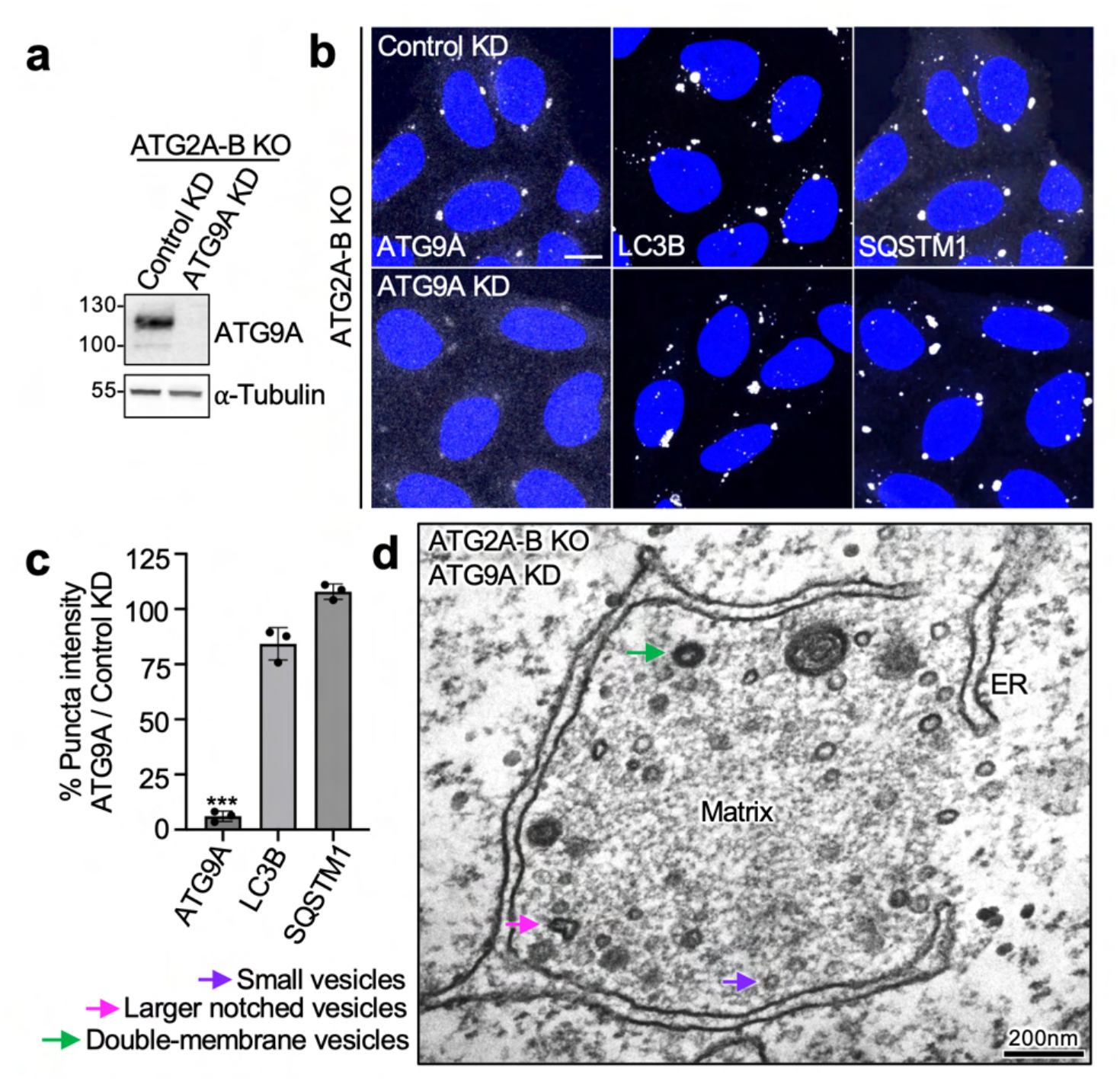
Autophagic machinery accumulates at aberrant PAS after ATG9A depletion. **a**, SDS-PAGE and immunoblot analysis of ATG2A-B-KO HeLa cells treated with control or ATG9A siRNAs to induce knockdown (KD), using antibodies to endogenous ATG9A and α-tubulin (loading control). The positions of molecular mass markers (in kDa) are indicated on the left. **b**, ATG2A-B-KO HeLa cells treated with control or ATG9A siRNAs were fixed, permeabilized, immunostained for endogenous ATG9A, LC3B, or SQSTM1 (grayscale), stained with DAPI (blue), and imaged by confocal fluorescence microscopy. The scale bar represents 10 μm. **c**, Punctum fluorescence intensity for ATG9A, LC3B, or SQSTM1 after ATG9A KD, expressed as a percentage of the corresponding control-KD value, from experiments such as those shown in panel b. Data are presented as mean ± SD (N = 3), with 12-24 cells analyzed per replicate per condition. Statistical significance was determined using unpaired, two-tailed t-tests with Welch’s correction relative to 100%. ***P < 0.001. **d**, TEM of a 40-nm section of ATG2A-B-KO HeLa cells treated with ATG9A siRNA. The scale bar represents 200 nm. Arrows denote small vesicles (purple), larger notched vesicles (magenta), and double-membrane vesicles (green).

Thin-section TEM of ATG2A-B-KO, ATG9A-KD cells revealed an electron-dense matrix surrounded by ER cisternae (Fig. 2d) similar to that observed in ATG2A-B-KO cells (Fig. 1k,l, Extended Data Fig. 1a,b). However, the number of small vesicles within this structure was markedly reduced, suggesting that ATG9A is a major component of these vesicles or is required for their formation.

### AP-4 cargoes SERINC1, SERINC3, DAGLB, and ATRAP accumulate at aberrant phagophore assembly sites in ATG2-deficient cells

Despite their marked reduction in number, some small vesicles persisted at aberrant PAS following ATG9A depletion (Fig. 2d, purple arrows), raising the possibility that these structures contain additional transmembrane proteins. Because ATG9A is an AP-4 cargo, we considered whether other AP-4 cargoes might be present in these residual vesicles. Among the reported AP-4 cargoes (Extended Data Table 1), the transmembrane proteins SERINC1 and SERINC3,^28^ DAGLB,^45^ and ATRAP,^31^ were of particular interest because they are some of the most firmly established AP-4 cargoes other than ATG9A, yet whether they are delivered to PAS remained unknown. To address this question, we examined their localization in HeLa cells subjected to double KD or KO of ATG2A and ATG2B.

Because there are no antibodies suitable for immunofluorescence microscopy of endogenous SERINC1 and SERINC3, these proteins were endogenously tagged with the fluorescent protein mClover3 by CRISPR-mediated knock-in (KI) (Extended Data Fig. 2a). ATG2A and ATG2B were depleted by siRNA-mediated KD in each KI line (Extended Data Fig. 2b). We observed that SERINC1-mClover3 and SERINC3-mClover3 largely colocalized with ATG9A at the TGN in WT cells, and accumulated together with ATG9A at aberrant PAS in ATG2A-B-KD cells (Fig. 3a,b). Likewise, both endogenous DAGLB (Fig. 3c) and ATRAP (Fig. 3d) localized to the TGN and cytoplasmic puncta in WT cells, but redistributed to aberrant PAS labeled with endogenous WIPI2 in ATG2A-B-KO cells. Similar redistributions were observed for transiently expressed SERINC1-GFP, SERINC3-GFP, DAGLB-GFP and ATRAP-GFP (Extended Data Fig. 2c-f).

**Fig. 3:**
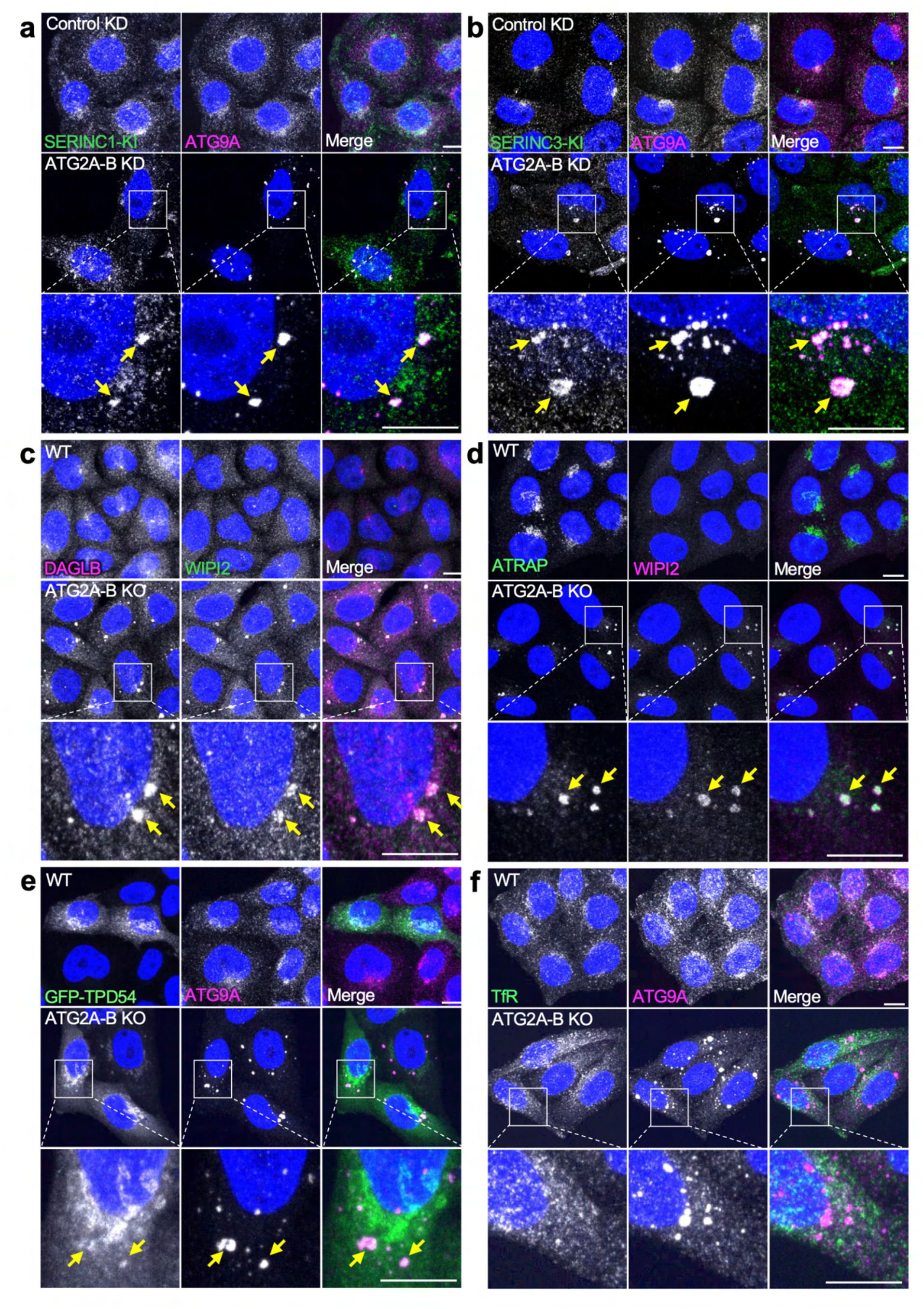
SERINC1, SERINC3, DAGLB, and ATRAP accumulate at aberrant PAS in ATG2A-B-deficient cells. **a,b**, SERINC1-mClover3 knock-in (KI) (a) or SERINC3-mClover3-KI (b) HeLa cells treated with control siRNAs or siRNAs targeting both ATG2A and ATG2B were fixed, permeabilized, and immunostained with antibodies to GFP to detect the mClover3 tag (green) and to endogenous ATG9A (magenta). **c,d**, WT and ATG2A-B-KO HeLa cells were fixed, permeabilized, and immunostained for endogenous DAGLB (magenta) and WIPI2 (green) (c), or ATRAP (green) and WIPI2 (magenta) (d). **e**, WT and ATG2A-B-KO HeLa cells transiently expressing GFP-TPD54 (green) were fixed, permeabilized, and immunostained for endogenous ATG9A (magenta). **f**, WT and ATG2A-B-KO HeLa cells were fixed, permeabilized, and immunostained for endogenous transferrin receptor (TfR) (green) and ATG9A (magenta). In all panels, nuclei were stained with DAPI (blue), images were acquired by confocal fluorescence microscopy, and the bottom row shows magnified views of the boxed regions in the corresponding overview images. Scale bars represent 10 μm. Colors refer to the merged images; individual protein channels are shown in grayscale. In panels a-e, yellow arrows indicate protein accumulation at aberrant PAS.

Recently, ATG9A vesicles were shown to constitute a subset of intracellular nanovesicles (INVs) characterized by the association of the peripheral membrane protein TPD54.^59^ TPD54 depletion also impairs autophagosome formation and autophagic flux.^59^ We therefore examined whether GFP-TPD54 associates with aberrant PAS in ATG2A-B-KO cells. Indeed, a subset of GFP-TPD54-positive puncta colocalized with endogenous ATG9A at aberrant PAS, although the majority of GFP-TPD54 localized elsewhere in the cell, most prominently in the Golgi region (Fig. 3e).

In contrast to the proteins described above, other reported AP-4 cargoes, including APP^40^ and sortilin,^46^ did not accumulate at aberrant PAS in ATG2A-B-KO cells (Extended Data Fig. 3a,b). Likewise, non-AP-4 cargoes, including the transferrin receptor (TfR) (Fig. 3f), SERINC2-GFP (Extended Data Fig. 3c), SERINC4-GFP (Extended Data Fig. 3d), and SERINC5-GFP (Extended Data Fig. 3e), did not accumulate at ATG9A-positive aberrant PAS. We also found that the lysosome marker LAMP1 was not present (Extended Data Fig. 3f), suggesting that accumulation in aberrant PAS is specific to proteins with roles in autophagosome biogenesis. Taken together, these observations indicate that a subset of reported AP-4 cargoes, including ATG9A, SERINC1, SERINC3, DAGLB, and ATRAP, selectively accumulates at aberrant PAS following ATG2A and ATG2B loss.

### AP-4 cargo accumulation at aberrant PAS depends on AP-4 and, to a lesser extent, on ATG9A

To determine whether AP-4 is required for the accumulation of its cargo proteins at aberrant PAS, we examined the localization of ATG9A-GFP, SERINC1-GFP, SERINC3-GFP, DAGLB-GFP, and ATRAP-GFP in ATG2A-B-KO cells treated for 168 h with siRNA targeting the ε subunit of AP-4 (Fig. 4a). AP-4 depletion largely prevented the accumulation of these proteins at aberrant PAS (Fig. 4b-d). These findings suggest that the accumulation of tagged ATG9A, SERINC1, SERINC3, DAGLB, and ATRAP at aberrant PAS depends on their AP-4-mediated export from the TGN.

**Fig. 4:**
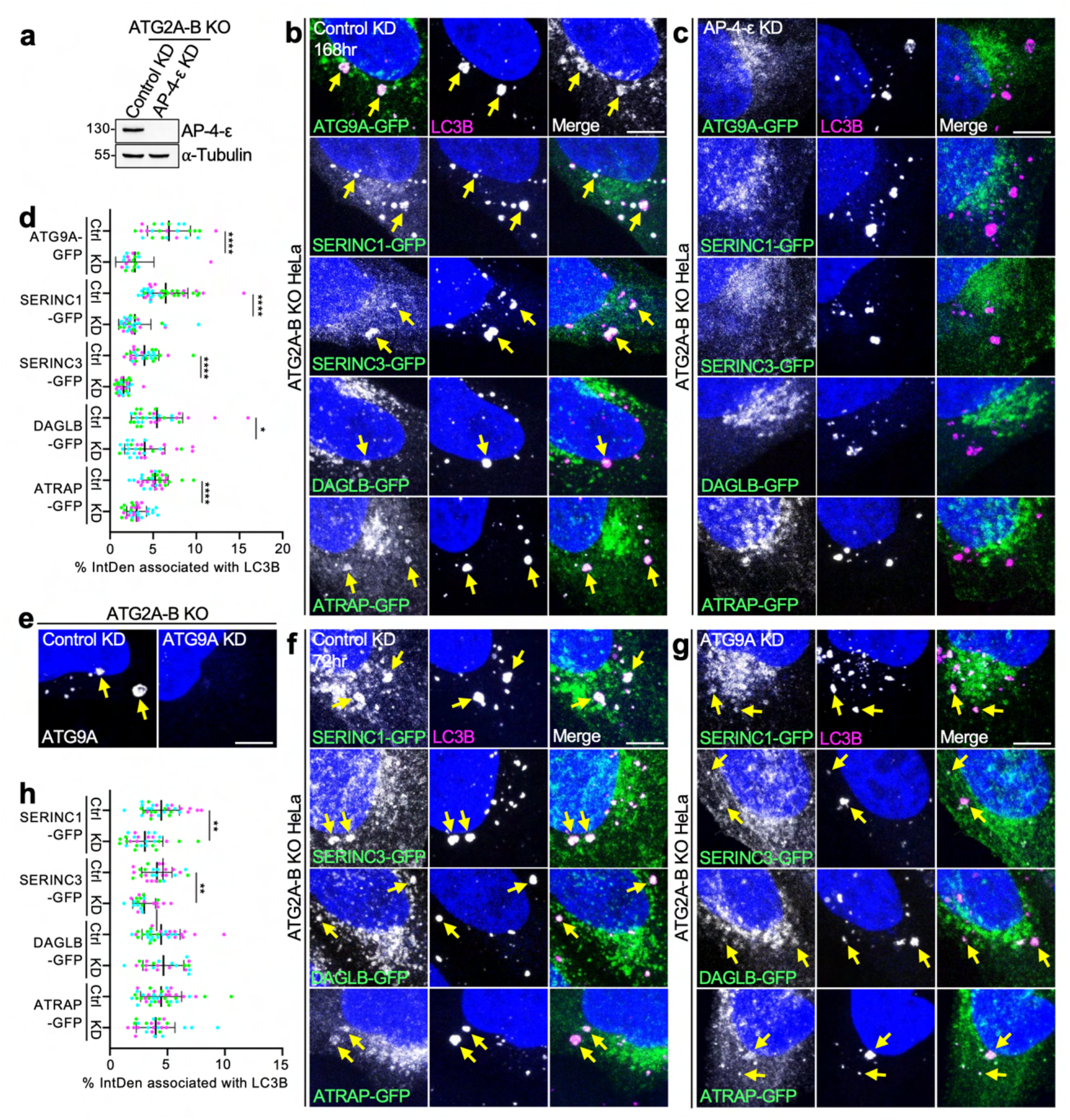
AP-4 cargo localization to aberrant PAS is dependent on AP-4 and largely independent of ATG9A. **a**, SDS-PAGE and immunoblot analysis of AP-4 ε and α-tubulin (loading control) in ATG2A-B-KO HeLa cells treated with control or AP-4-ε siRNA for 168 h. The positions of molecular mass markers (in kDa) are indicated on the left. **b,c**, ATG2A-B-KO HeLa cells treated with control (b) or AP-4-ε (c) siRNA for 168 h were transiently transfected with plasmids encoding ATG9A-GFP, SERINC1-GFP, SERINC3-GFP, DAGLB-GFP, or ATRAP-GFP (green), fixed, permeabilized, and immunostained for endogenous LC3B (magenta). **d**, SuperPlots of the percentage of total cellular GFP fluorescence integrated density (IntDen) overlapping LC3B-positive regions from experiments such as those shown in panels b and c. Data are presented as mean ± SD from three independent experiments (N = 3), with 5-16 cells analyzed per replicate per condition (n = 5-16). **e**, ATG2A-B-KO HeLa cells treated with control or ATG9A siRNA for 72 h were fixed, permeabilized, and immunostained for endogenous ATG9A (grayscale). **f,g**, ATG2A-B-KO HeLa cells treated with control (f) or ATG9A (g) siRNA for 72 h were transiently transfected with plasmids encoding SERINC1-GFP, SERINC3-GFP, DAGLB-GFP, or ATRAP-GFP (green), fixed, permeabilized, and immunostained for endogenous LC3B (magenta). **h**, SuperPlots of the percentage of total cellular GFP fluorescence IntDen overlapping LC3B-positive regions from experiments such as those shown in panels f and g. Data are presented as mean ± SD (N = 3), with 5-15 cells analyzed per replicate per condition (n = 5-15). In panels b,c and e-g, nuclei were stained with DAPI (blue), images were acquired by confocal fluorescence microscopy, and scale bars represent 5 μm. Colors refer to the merged images; individual protein channels are shown in grayscale. In panels b and e-g, yellow arrows indicate protein accumulation at aberrant PAS. In panels d and h, statistical significance was determined by unpaired, two-tailed Welch’s t-tests. *P < 0.05, **P < 0.01, ****P < 0.0001.

We next asked whether the accumulation of SERINC1, SERINC3, DAGLB, and ATRAP at aberrant PAS also depends on ATG9A. We observed that ATG9A depletion in ATG2A-B-KO cells (Figs. 2a and 4e) partially reduced the accumulation of SERINC1-GFP and SERINC3-GFP at LC3B-positive PAS, whereas that of DAGLB-GFP and ATRAP-GFP was not significantly affected (Fig. 4f-h). The effects on SERINC1-GFP and SERINC3-GFP were substantially weaker than those observed upon AP-4 depletion (Fig. 4a-d), indicating that their accumulation at aberrant PAS depends more strongly on AP-4 than on ATG9A.

### Simultaneous loss of SERINC1 and SERINC3 or overexpression of DAGLB impairs autophagy

Having established that SERINC1, SERINC3, DAGLB, and ATRAP are targeted to PAS in an AP-4-dependent manner, we next asked whether, like ATG9A, these proteins contribute to autophagy. We assessed the effects of their loss using three complementary approaches: immunofluorescence microscopy of endogenous LC3B under basal conditions (Fig. 5a,d-f), immunoblot analysis of LC3B lipidation and turnover (Fig. 5g-j), and flow cytometric analysis of autophagic flux using a tandem GFP-mCherry-LC3B reporter (Fig. 6a,b). SERINC1-KO, SERINC3-KO, SERINC1-SERINC3 double-KO (SERINC1-3-KO), and DAGLB-KO HeLa cells were generated using CRISPR-Cas9. SERINC1-KO and SERINC3-KO clones were validated by genomic sequencing of the targeted loci (Extended Data Fig. 4), whereas DAGLB-KO clones were validated by immunoblotting (Fig. 5b). ATRAP was transiently depleted by siRNA, and its depletion was confirmed by immunoblotting (Fig. 5c).

**Fig. 5:**
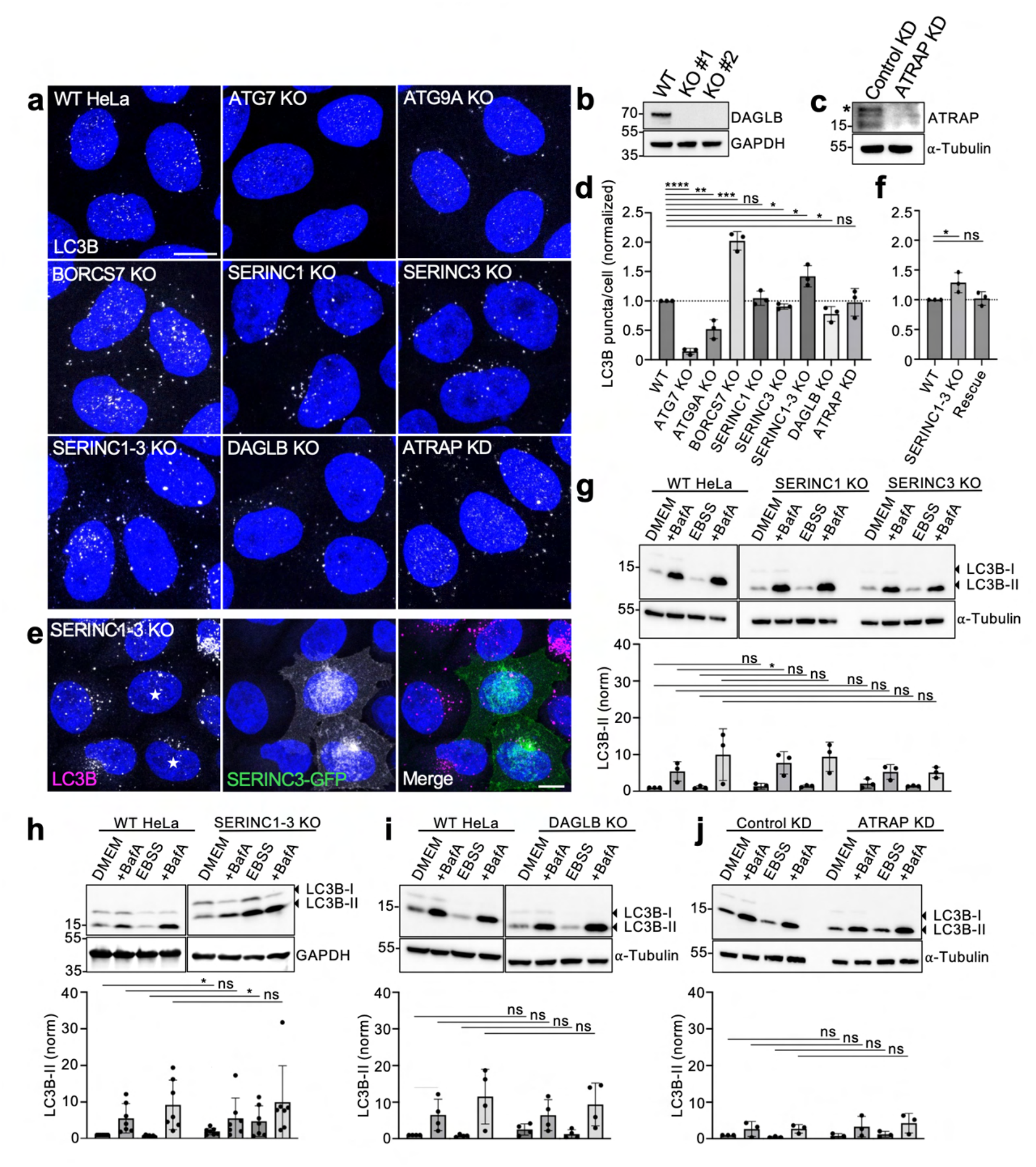
Simultaneous loss of SERINC1 and SERINC3 impairs autophagy. **a**, WT, ATG7-KO, ATG9A-KO, BORCS7-KO, SERINC1-KO, SERINC3-KO, SERINC1-SERINC3 double-knockout (SERINC1-3-KO), and DAGLB-KO HeLa cells, together with ATRAP-KD HeLa cells, were fixed, permeabilized, immunostained for endogenous LC3B (grayscale), stained with DAPI (blue), and imaged by confocal fluorescence microscopy. Scale bars represent 10 μm. **b**, SDS-PAGE and immunoblot analysis of endogenous DAGLB and GAPDH (loading control) in WT and two DAGLB-KO HeLa cell clones (#1 and #2). c, SDS-PAGE and immunoblot analysis of endogenous ATRAP and α-tubulin (loading control) in WT HeLa cells treated with control or ATRAP siRNAs for 72 h. The asterisk indicates a band with the predicted molecular mass of ATRAP. **d**, Number of LC3B puncta per cell normalized to WT from experiments such as those shown in panel a. Data are presented as mean ± SD (N = 3), with 11-44 cells analyzed per replicate per condition (n = 11-44). Statistical significance was determined by unpaired, two-tailed t-tests. **e**, SERINC1-3-KO HeLa cells transiently expressing SERINC3-GFP (green) were fixed, permeabilized, and immunostained for endogenous LC3B (magenta). Nuclei were stained with DAPI (blue). Individual protein channels are shown in grayscale. Asterisks indicate SERINC3-GFP-expressing cells. The scale bar represents 10 μm. f, Number of LC3B puncta per cell in WT, SERINC1-3-KO, and SERINC1-3-KO cells expressing SERINC3-GFP, normalized to WT cells, from experiments such as those shown in panel e. Data are presented as mean ± SD (N = 3), with 10-36 cells analyzed per replicate per condition (n = 10-36). Statistical significance was determined by unpaired, two-tailed t-tests. **g-i**, SDS-PAGE and immunoblot analysis of endogenous LC3B and α-tubulin (g,i) or GAPDH (h) as loading controls in WT, SERINC1-KO, and SERINC3-KO HeLa cells (g); WT and SERINC1-3-KO HeLa cells (h), or WT and DAGLB-KO HeLa cells (i). Cells were maintained in DMEM or starved in EBSS for 2 h, in the presence or absence of 100 nM bafilomycin A1 (BafA). j, As in panels g-i, but with WT HeLa cells treated with control or ATRAP siRNAs for 72 h. In panels b,c and g-j, the positions of molecular mass markers (in kDa) are indicated on the left, and the positions of DAGLB, ATRAP, LC3B-I (cytosolic) and LC3B-II (lipidated) and control proteins are indicated on the right. In panels g-j, LC3B-II levels were normalized to the corresponding loading control and then to WT or control-KD cells, as appropriate. Data are presented as mean ± SD from N = 3–7 experiments. Statistical significance was determined by paired t-tests. In panels d,f and g-j, *P < 0.05, **P < 0.01, ***P < 0.001, ****P < 0.0001; ns, not significant.

**Fig. 6:**
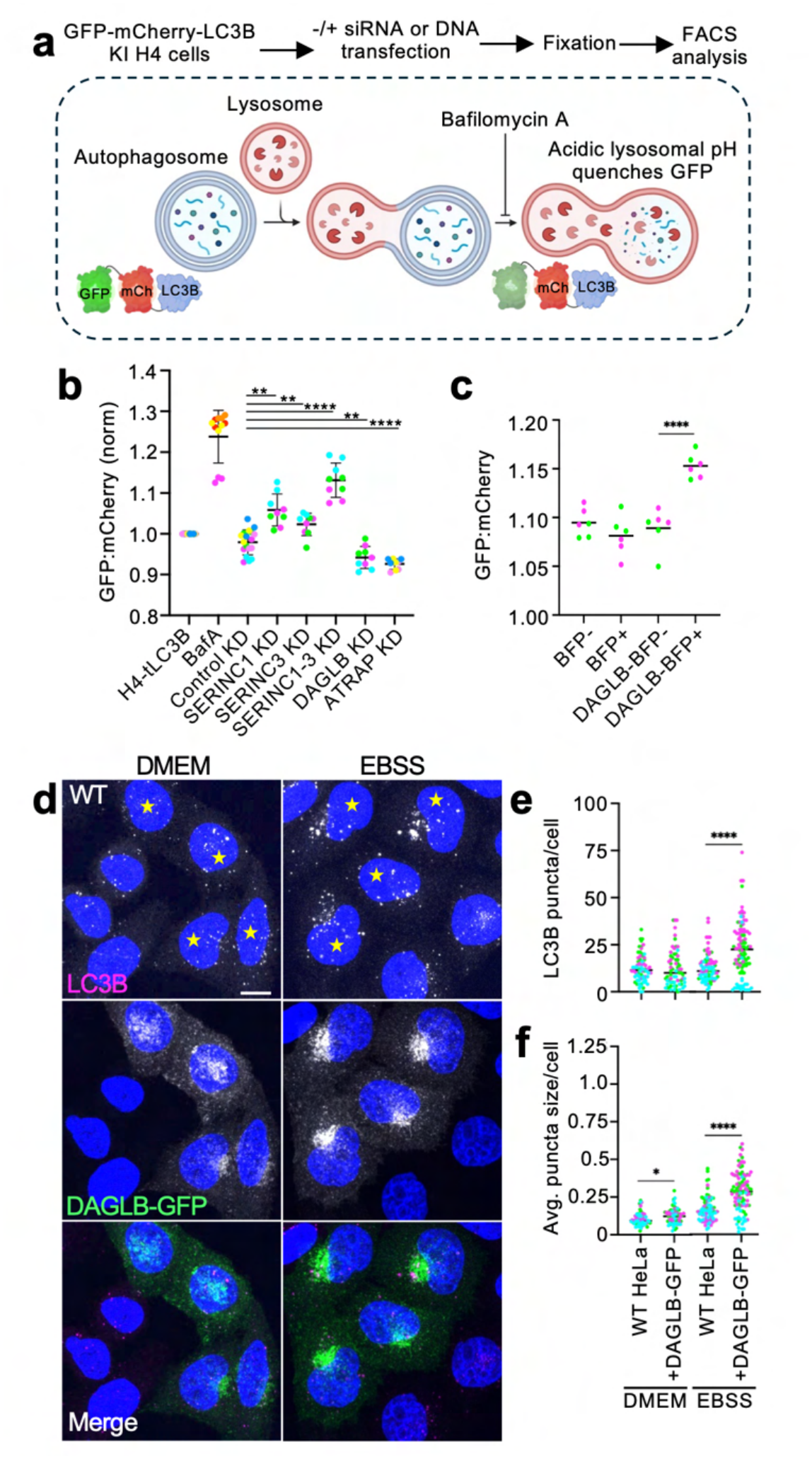
SERINC1 and SERINC3 promote autophagic flux while DAGLB restrains it. **a**, Schematic of the flow cytometry-based tandem-LC3B reporter assay. H4 cells gene-edited to express endogenous LC3B with an N-terminal tandem GFP-mCherry tag (H4-tLC3B) were left untreated or transfected with siRNAs or expression plasmids. Cells were subsequently fixed, and GFP and mCherry fluorescence intensities were analyzed by flow cytometry. The schematic illustrates GFP quenching after delivery to acidic lysosomal compartments. **b**, GFP:mCherry fluorescence ratio, normalized to untreated H4-tLC3B cells, following treatment with 100 nM bafilomycin A1 (BafA) for 2 h; control, SERINC1, SERINC3, combined SERINC1-SERINC3, or DAGLB siRNAs for 168 h; or control or ATRAP siRNAs for 72 h. Data are presented as mean ± SD of n=3, with at least 50,000 cells analyzed per n, from 3 or 4 independent experiments per condition. Statistical significance was determined by paired, two-tailed t-tests of control siRNA treatment. **c**, GFP:mCherry fluorescence ratios in BFP-negative and BFP-positive subpopulations of H4-tLC3B cells transfected with a plasmid encoding BFP alone or DAGLB-BFP. Data are presented as mean of n = 3, with at least 10,000 cells analyzed per n, from 2 independent experiments. Statistical significance was determined by unpaired, two-tailed t-tests. **d**, WT HeLa cells were transiently transfected with a plasmid encoding DAGLB-GFP (green), maintained in DMEM or starved in EBSS for 2 h, fixed, permeabilized, immunostained for endogenous LC3B (magenta), stained with DAPI (blue), and imaged by confocal fluorescence microscopy. Individual protein channels are shown in grayscale. Scale bars represent 10 μm. Cells with visible GFP signal are identified by yellow stars. **e,f**, SuperPlots of LC3B puncta per cell (e) and mean LC3B punctum size per cell (pixels^2^) (f) in DAGLB-GFP-negative and DAGLB-GFP-positive cells under the conditions shown in panel d. Data are presented as mean ± SD (N = 3), with 9-57 cells analyzed per replicate per condition. Statistical significance was determined by unpaired, two-tailed t-tests. In panels b,c,e,f, *P < 0.05, **P < 0.01, ****P < 0.0001.

We first quantified endogenous LC3B puncta under basal conditions by immunofluorescence microscopy, using ATG7-KO, ATG9A-KO, and BORCS7-KO cells as controls (Fig. 5a,d). As expected, loss of ATG7, which is required for LC3 lipidation,^60^ largely eliminated LC3B puncta, whereas ATG9A loss resulted in a partial reduction. In contrast, BORCS7-KO cells, in which autophagosome-lysosome fusion is impaired,^61^ exhibited an increased number of LC3B puncta. Loss of SERINC1 had no significant effect on the number of LC3B puncta, whereas loss of SERINC3 produced a slight reduction. However, simultaneous loss of SERINC1 and SERINC3 significantly increased the number of LC3B puncta. This increase was reversed by transient expression of SERINC3-GFP in SERINC1-3-KO cells (Fig. 5e,f). DAGLB-KO cells showed a slight but significant reduction in the number of LC3B puncta, whereas ATRAP KD had no significant effect (Fig. 5a,d).

We next examined LC3B-II protein levels by immunoblot analysis to assess the effect of these perturbations on autophagosome abundance and turnover (Fig. 5g-j). Cells were maintained in complete medium (DMEM) or starvation medium (EBSS) for 2 h, in the absence or presence of bafilomycin A1 (BafA) to inhibit lysosomal acidification, and thereby inhibit LC3B-II degradation. As expected, BafA caused marked accumulation of LC3B-II in WT cells under both fed and starved conditions (Fig. 5g-j). Loss of either SERINC1 or SERINC3 alone had little or no effect on LC3B-II levels (Fig. 5g). In contrast, SERINC1-3-KO cells exhibited significantly increased LC3B-II levels under both fed and starved conditions in the absence of BafA (Fig. 5h), consistent with the accumulation of LC3B puncta observed by immunofluorescence microscopy. Addition of BafA abrogated the differences between WT and SERINC1-3-KO cells. DAGLB KO or ATRAP KD had no significant effect on LC3B-II levels under the conditions examined (Fig. 5i,j).

We also assessed autophagic flux in H4 cells in which endogenous LC3B was tagged with tandem GFP-mCherry (tLC3B) using CRISPR-Cas9 gene editing (H4-tLC3B cells) (Fig. 6a).^62,63^ LC3B-positive autophagic structures initially exhibit both GFP and mCherry fluorescence, but, as autolysosomes acidify following autophagosome-lysosome fusion, GFP fluorescence is quenched. The GFP:mCherry fluorescence ratio thus provides a readout of LC3B delivery to autolysosomes and/or autolysosomal acidification, with a higher ratio consistent with reduced autophagic flux. As a control, BafA treatment markedly increased this ratio (Fig. 6b). Individual SERINC1 or SERINC3 KD caused a small but significant increase in the ratio, whereas simultaneous KD of both proteins produced a substantially greater increase (Fig. 6b). This finding supports largely redundant roles for these proteins in promoting autophagic flux. In contrast, DAGLB or ATRAP KD caused a small though significant decrease in the GFP:mCherry ratio (Fig. 6b).

The slight decreases in LC3B puncta (Fig. 5a,d) and GFP:mCherry ratio (Fig. 6b) in DAGLB-KO and DAGLB-KD cells, respectively, raised the possibility that DAGLB restrains autophagy. In line with this interpretation, transient transfection of H4-tLC3B cells with DAGLB-BFP revealed a higher tLC3B GFP:mCherry ratio in DAGLB-BFP-positive cells relative to DAGLB-BFP-negative cells (Fig. 6c). Similarly, immunofluorescence microscopy showed that WT HeLa cells transiently expressing DAGLB-GFP exhibited more LC3B puncta under starvation conditions (Fig. 6d,e) and larger LC3B puncta under both fed and starved conditions relative to untransfected cells (Fig. 6f). These observations are consistent with DAGLB negatively regulating autophagic flux.

Together, these results reveal distinct effects of depleting PAS-targeted AP-4 cargoes on autophagy. Whereas depletion of SERINC1 or SERINC3 individually had little or no effect on autophagy, their combined depletion resulted in LC3B-II accumulation, consistent with impaired autophagic flux. In contrast, DAGLB depletion slightly reduced the number of LC3B puncta and the tLC3B GFP:mCherry ratio, whereas DAGLB overexpression increased the number and/or size of LC3B puncta and the tLC3B GFP:mCherry ratio. Although ATRAP depletion also slightly decreased the tLC3B GFP:mCherry ratio, the absence of corresponding changes in LC3B puncta or LC3B-II levels suggests that its effect on autophagy is limited under the conditions examined. From these observations, we conclude that SERINC1 and SERINC3 play partially redundant roles in the promotion of autophagic flux, while DAGLB likely acts as a negative regulator of autophagic flux.

### SERINC1 and SERINC3 function at a late stage of the autophagic pathway

To investigate the stage of autophagy at which SERINC1 and SERINC3 act, we further characterized the accumulation of LC3B puncta in SERINC1-3-KO cells. Compared with WT cells, SERINC1-3-KO cells exhibited more and larger LC3B puncta under both fed and starved conditions (Fig. 7a-c). To assess the association of these puncta with LAMP1-positive compartments, we co-stained fed and starved WT and SERINC1-3-KO cells for endogenous LC3B and LAMP1 and examined them by confocal fluorescence microscopy (Fig. 7d). Using Fiji, we represented LC3B puncta as points, generated a mask from the LAMP1 signal, and quantified the percentage of LC3B points overlapping the LAMP1 mask (Fig. 7e). Although LC3B puncta were more numerous in SERINC1-3-KO cells, the percentages classified as LAMP1-negative or LAMP1-positive were similar between genotypes under both conditions (Fig. 7f). Together with the increase in total punctum number, these similar proportions suggest accumulation of both populations of LC3B puncta. However, LAMP1 overlap alone cannot distinguish all tethered autophagosomes from fused compartments and therefore does not establish whether the defect occurs before or after fusion.

**Fig. 7:**
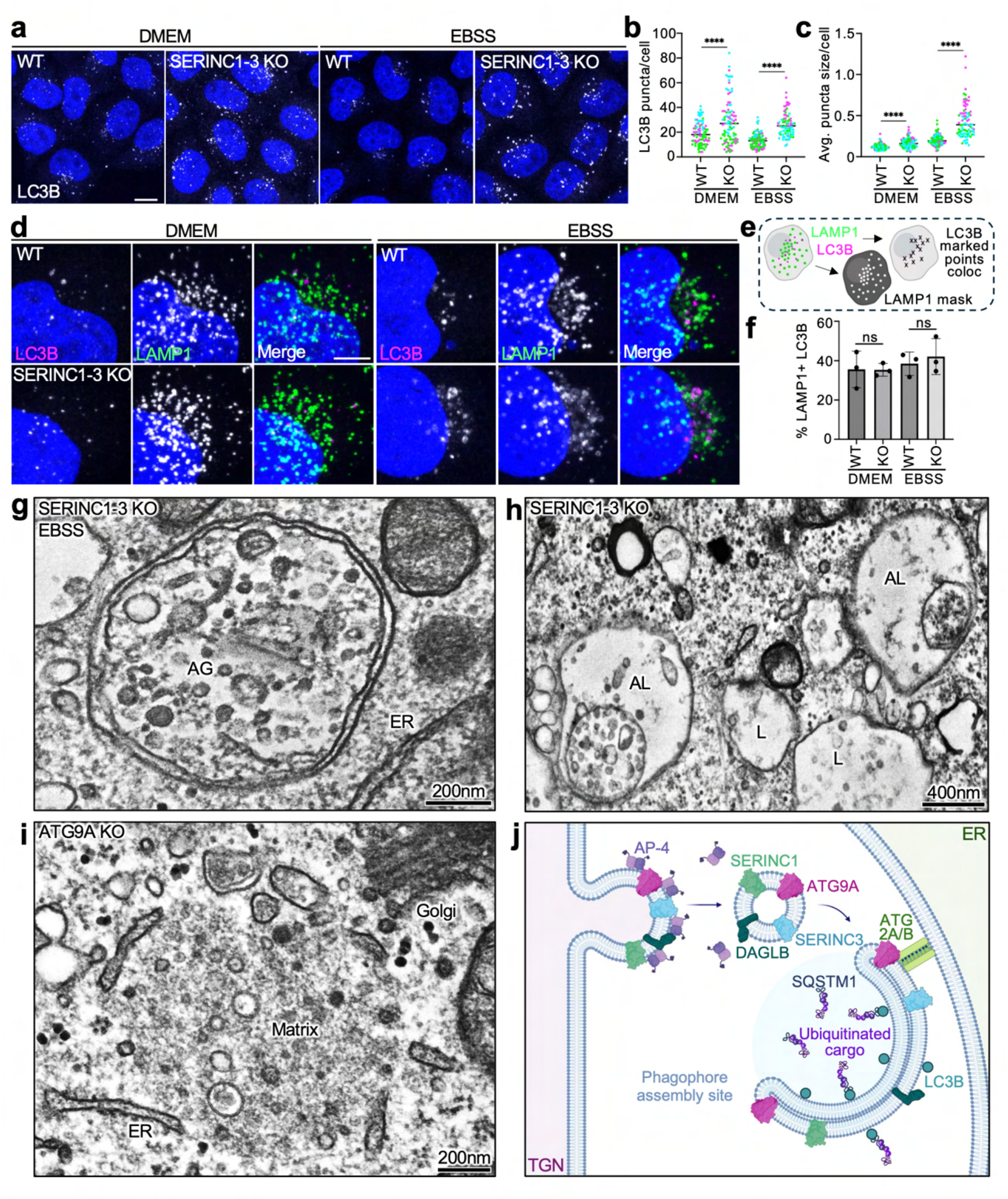
SERINC1 and SERINC3 act at a late stage of autophagy. **a**, WT and SERINC1-3-KO HeLa cells maintained in DMEM or starved in EBSS for 2 h were fixed, permeabilized, immunostained for endogenous LC3B (grayscale), stained with DAPI (blue), and imaged by confocal fluorescence microscopy. The scale bar represents 10 μm. b,c, SuperPlots representing the number of LC3B puncta per cell (b) and mean LC3B punctum size per cell (pixels^2^) (c) from experiments such as those shown in panel a. Data are presented as mean ± SD (N = 3), with 15-41 cells analyzed per replicate per condition. Statistical significance was determined by unpaired, two-tailed t-tests. ****P < 0.0001. **d**, WT and SERINC1-3-KO HeLa cells maintained in DMEM or starved in EBSS for 2 h were fixed, permeabilized, immunostained for endogenous LC3B (magenta) and LAMP1 (green), stained with DAPI (blue), and imaged by confocal fluorescence microscopy. Individual protein channels are shown in grayscale. The scale bar represents 5 μm. **e**, Schematic of the image-analysis procedure used to quantify the percentage of LC3B puncta overlapping LAMP1-positive regions in panel d, with results shown in panel f. LC3B puncta were converted to marked points, and a binary mask was generated from the LAMP1 signal. LC3B points overlapping the LAMP1 mask were classified as LAMP1-positive. **f**, Percentage of LC3B puncta overlapping the LAMP1 mask in WT and SERINC1-3-KO HeLa cells under the conditions shown in panel d. Data are presented as mean ± SD (N = 3), with 15-41 cells analyzed per replicate per condition. Statistical significance was determined by unpaired, two-tailed t-tests. ns, not significant. **g**, TEM of an 40-nm section of SERINC1-3-KO HeLa cells starved in EBSS for 2 h. AG denotes an autophagosome and ER denotes endoplasmic reticulum. The scale bar represents 200 nm. **h**, TEM of an 80-nm section of SERINC1-3-KO HeLa cells. AL denotes autolysosomes and L denotes lysosomes. The scale bar represents 400 nm. **i**, TEM of a 40-nm section of ATG9A-KO HeLa cells. The scale bar represents 200 nm. **j**, Working model of AP-4-mediated delivery of ATG9A, SERINC1, SERINC3, and DAGLB from the *trans*-Golgi network (TGN) to phagophore assembly sites.

To further characterize the accumulated compartments, we examined SERINC1-3-KO cells by thin-section transmission electron microscopy (TEM). This analysis revealed an accumulation of vacuoles containing heterogeneous luminal material, including double-membrane profiles that looked like normal autophagosomes (Fig. 7g), and endolysosomal structures including autolysosomes and lysosomes (Fig. 7h). These structures were more numerous than in WT cells and were profoundly different from the aberrant PAS observed in ATG9A-KO cells (Fig. 7i), suggesting distinct consequences of combined SERINC1 and SERINC3 loss and ATG9A loss for autophagic compartment morphology.

Together with the reduced autophagic flux described above, the accumulation of LC3B-positive structures and vacuoles with autophagosomal or endolysosomal features is consistent with impaired late-stage autophagic maturation or clearance in SERINC1-3-KO cells, although the precise step affected remains to be determined.

## Discussion

The trapping of autophagy machinery components at aberrant PAS in ATG2A-B-KO cells revealed that several previously reported AP-4 cargoes accumulate at these sites in an AP-4-dependent manner. Among them is ATG9A, a phospholipid scramblase that supports autophagosome formation and expansion.^8,9,10,11^ Its paralog ATG9B also accumulates at aberrant PAS, consistent with its scramblase activity and ability to compensate for ATG9A loss,^54,55^ although its dependence on AP-4 remains to be established. Additional AP-4 cargoes that accumulated at these sites include SERINC1, SERINC3, DAGLB, and ATRAP. In contrast, other reported AP-4 cargoes, including APP and sortilin, as well as the non-AP-4 cargoes examined, did not show such accumulation. These findings support a broader, but still selective, role for AP-4 in sorting cargoes for delivery from the TGN to PAS.

The targeting of these AP-4 cargoes to PAS is consistent with previous proteomic studies that identified them in vesicle preparations that may correspond to TGN-to-PAS transport intermediates. SERINC1, SERINC3, DAGLB, and ATRAP were detected in immunoisolated ATG9A-positive vesicles,^64^ while SERINC1, DAGLB, and ATRAP were also identified in the combined proteome of TPD54-associated intracellular nanovesicles (INVs).^59^ Our observation that only a fraction of TPD54 accumulates at aberrant PAS is consistent with ATG9A vesicles constituting a subset of INVs. Moreover, proteomic analysis of vesicles generated in a cell-free budding assay revealed reduced abundance of ATG9A, DAGLB, and ATRAP when AP-4-deficient cytosol was used, supporting their shared dependence on AP-4 for vesicular export.^31^ Together, these observations support the notion that these cargoes travel from the TGN to PAS in shared carriers, although whether they coexist within individual vesicles remains to be established.

In addition to its role in autophagosome formation and expansion, ATG9A contributes to plasma membrane repair,^65,66^ lysosome repair,^67^ neurite outgrowth,^68^ directed cell migration,^69^ lipid droplet homeostasis and mitochondrial fatty acid utilization,^49^ and viral replication and infectivity,^70,71^ although the extent to which these contributions are direct or indirect remains unclear. Other AP-4 cargoes also have functions outside autophagy: SERINC3 restricts retroviral infectivity,^72,73^ DAGLB participates in endocannabinoid biosynthesis,^45,74^ and ATRAP regulates angiotensin II type 1 receptor trafficking and signaling.^75,76^ In ATG2A-B-KO cells, the marked accumulation of these proteins at aberrant PAS suggests that these stalled autophagic intermediates act as a sink for AP-4 cargoes. Continued delivery and impaired retrieval could contribute to their redistribution from the TGN, and likely reduce their availability at other functional sites.

A possible explanation for this entrapment is that efficient retrieval of ATG9A from PAS depends on phagophore expansion driven by ATG2-mediated lipid delivery from the ER. The wedge-like shape of the ATG9A homotrimer could favor localization to the highly curved phagophore rim,^8^ from which retrieval to the TGN could occur. ATG9A’s shape could also contribute to the formation or stabilization of the small, highly curved vesicles that deliver AP-4 cargoes to PAS. However, SERINC1, SERINC3, DAGLB, and ATRAP still accumulate at these sites in ATG9A-depleted cells, with only the SERINCs showing a small reduction. Thus, cargo accumulation at aberrant PAS depends more strongly on AP-4 than on ATG9A. These results are consistent with AP-4 being the main driver of vesicle formation and cargo sorting in this pathway.

The redistribution of these additional AP-4 cargoes to aberrant PAS in ATG2A-B-KO cells raised the possibility that they actively participate in autophagy. ATG9A and ATG9B function in the early stages of autophagy by scrambling phospholipids delivered by ATG2 proteins, thereby enabling autophagosomal membrane expansion.^8,9,10,11,55^ Our functional analyses show that SERINC1 and SERINC3 are not just targeted to PAS, but also act redundantly to maintain efficient autophagic flux. Their combined loss resulted in increased numbers and sizes of LC3B puncta and the accumulation of autophagosomes and autolysosomes. Despite the increased punctum number, the fraction associated with LAMP1-positive structures in SERINC1-3-KO cells remained unchanged, consistent with impaired autophagosome maturation or fusion.

Lipid scrambling provides a possible mechanistic explanation for this late-stage role. SERINC proteins were originally named for their reported ability to enhance incorporation of serine into phosphatidylserine and sphingolipids.^77^ Subsequent studies, however, demonstrated that SERINC3, SERINC2, and SERINC5 have phospholipid-scrambling activity.^73^ A comparable activity for SERINC1 is predicted by sequence homology but remains to be established. Our observation that SERINC1 and SERINC3, but not SERINC2, SERINC4, or SERINC5, accumulate at aberrant PAS in ATG2A-B-KO cells indicates selective targeting of particular SERINC family members to these sites.

The scramblase activity of SERINC3 suggests that transbilayer lipid equilibration may be required after phagophore expansion by ATG2-ATG9, although the exact step remains to be determined. Scrambling could adjust bilayer packing and curvature at the rim to allow phagophore sealing, as previously shown in yeast.^78^ Alternatively, transbilayer lipid movement could facilitate membrane insertion or activity of the SNAREs STX17 and YKT6, involved in autophagosome-lysosome fusion,^79,80,81,82^ or relieve outer-leaflet tension during fusion pore opening.^83^ By analogy with the ATG2-ATG9A partnership, SERINC1 and SERINC3 may similarly cooperate with a bridge-like lipid-transfer protein. One such protein in yeast, Vps13, contributes to phagophore expansion through lipid transfer in parallel with Atg2^84^ and has also been implicated in post-closure maturation and autophagosome-vacuole fusion.^85^ It remains to be determined whether mammalian SERINCs cooperate with VPS13 proteins or other lipid-transfer machinery.

DAGLB appears to operate differently in lipid regulation, as our findings support a potential role in restraining autophagic flux. DAGLB loss caused small but significant decreases in LC3B puncta number and tLC3B GFP:mCherry ratio, without significant changes in LC3B-II levels. Conversely, DAGLB overexpression increased the tLC3B GFP:mCherry ratio, consistent with reduced delivery of the reporter to acidic compartments and/or impaired acidification. DAGLB hydrolyzes arachidonoyl-containing DAG to generate 2-arachidonoylglycerol (2-AG), which can be further cleaved to arachidonic acid (AA).^74^ In neurons, AP-4 mediates the anterograde transport of DAGLB to axons, where 2-AG signaling drives axon growth and guidance.^45^ Two nonexclusive mechanisms could connect DAGLB activity to autophagy. DAG consumption could attenuate pro-autophagic signaling, as demonstrated for DAG-dependent signaling in antibacterial autophagy.^86^ Alternatively, metabolism of DAGLB-derived 2-AG could generate lipids that inhibit autophagy.^87^

Although ATRAP exhibits trafficking patterns similar to the other AP-4 cargoes described here, its depletion did not yield a consistent autophagic phenotype in our standard assays. The small decrease in the tLC3B reporter ratio was not accompanied by detectable changes in LC3B puncta or LC3B-II levels. ATRAP has been characterized as a regulator of angiotensin II type 1 receptor trafficking and signaling,^75^ but whether this receptor-regulatory function intersects with autophagy has yet to be established. A possible context-dependent role for ATRAP in autophagy under specific stresses or physiological conditions remains to be investigated.

Our findings show that cargo accumulation at aberrant PAS can help identify candidate autophagy regulators whose functions may be obscured by redundancy, as for SERINC1 and SERINC3, and can help identify subtle loss-of-function phenotypes, as for DAGLB, in conventional single-gene silencing screens. The selective accumulation of this subset of AP-4 cargoes at PAS raises the question of how their trafficking differs from that of other reported AP-4 cargoes, such as APP^40,41,43^ and sortilin,^46^ which traffic to the endolysosomal system. Although APP and sortilin are partially retained at the TGN under AP-4-deficient conditions, they do not accumulate at aberrant PAS upon combined ATG2A and ATG2B loss. This divergence suggests that cargo selection by AP-4 is only one part in a sorting process, and may involve additional recognition events directing cargoes to distinct compartments.

Our findings thus support a model in which AP-4 coordinates the delivery of multiple lipid-handling proteins to PAS for participation in different stages of the autophagic pathway (Fig. 7j). This model broadens the potential consequences of AP-4 deficiency beyond ATG9A missorting to include altered localization of additional autophagy regulators. These results strengthen the mechanistic connection of human AP-4 deficiency to autophagic dysfunction^36^ and, importantly, identify several additional targets for potential therapeutic intervention.

## Methods

### Antibodies

The following primary antibodies were used for immunoblotting (IB) and/or immunofluorescence microscopy (IF), with suppliers, catalog numbers, and working dilutions indicated in parentheses: rabbit anti-ATG2A (Proteintech, 23226-1-AP, IB: 1:500); rabbit anti-ATG2B (Proteintech, 25155-1-AP, IB: 1:500); HRP-conjugated mouse anti-α-tubulin (clone DM1A; Santa Cruz Biotechnology, sc-32293 HRP, IB: 1:2,500); rabbit anti-ATG9A (Abcam, ab108338, IB: 1:2,000, IF: 1:200); sheep anti-TGN46 (Bio-Rad, AHP500G, IF: 1:500); rabbit anti-LC3B (Cell Signaling Technology, 3868, IB: 1:1,000, IF: 1:250); guinea pig anti-p62 (SQSTM1) (MBL, PM066, IF: 1:250); mouse anti-WIPI2 (Abcam, ab105459, IF: 1:100); chicken anti-GFP (Life Technologies Corporation, A10262, IF: 1:200); rabbit anti-GFP to detect mClover3 (Abcam, ab6556, IB: 1:1,500); rabbit anti-DAGLB (Abcam, ab191159, IB: 1:1,000, IF: 1:100); rabbit anti-ATRAP (Invitrogen, PA5-60617, IB: 1:1,000, IF: 1:100); mouse anti-TfR (clone H68.4; Santa Cruz Biotechnology, sc-65882, IF: 1:100); rabbit anti-APP (Abcam, ab32136, IF: 1:100); rabbit anti-Sortilin (Abcam, ab188586, IF: 1:100); mouse anti-AP-4 ε (BD Biosciences, 612028, IB: 1:400); mouse anti-LAMP1 (DSHB, H4A3-c, IF: 1:100) and HRP-conjugated mouse anti-GAPDH (Proteintech, HRP-60004, IB: 1:2,500). For IB, the following secondary antibodies were used: HRP-conjugated goat anti-rabbit IgG (Jackson ImmunoResearch, 111-035-003, 1:2,000) and HRP-conjugated donkey anti-mouse IgG (Jackson ImmunoResearch, 715-035-150, 1:2,000). For IF, the following secondary antibodies were used, all at a dilution of 1:1,000: Alexa Fluor 488-conjugated donkey anti-rabbit IgG (Invitrogen, A-21206); Alexa Fluor 546-conjugated donkey anti-rabbit IgG (Invitrogen, A-10040); Alexa Fluor 555-conjugated donkey anti-mouse IgG (Invitrogen, A-31570); Alexa Fluor 488-conjugated donkey anti-mouse IgG (Invitrogen, A-21202); Alexa Fluor 647-conjugated donkey anti-sheep IgG (Invitrogen, A-21448); and Alexa Fluor 488-conjugated goat anti-guinea pig IgG (Invitrogen, A-11073).

### Immunoblotting

Cells were harvested, pelleted at 1,000 × g for 1 min at 4 °C, washed with phosphate-buffered saline (PBS), and centrifuged again under the same conditions. Cell pellets were resuspended in lysis buffer (50 mM Tris-HCl, pH 7.4, 150 mM NaCl, and 1% Triton X-100) supplemented with cOmplete EDTA-free Protease Inhibitor Cocktail (Roche, 11873580001), using 100 µL of buffer per 1 × 10⁶ cells, and incubated on ice for 15 min. Cell debris was pelleted at 15,000 × g for 15 min at 4 °C, and the clarified lysates were collected. The lysates were mixed with 4× Laemmli sample buffer (LSB; Bio-Rad, 1610747) supplemented with β-mercaptoethanol (β-ME) to obtain a final LSB concentration of 1×. Alternatively, the culture medium was aspirated, and cells were lysed directly in 1× LSB containing β-ME, prepared in water, with moderate shaking for 10 min. Lysates were collected and heated at 95 °C for 5 min, except for samples used for ATG9A, SERINC1, or SERINC3 immunoblotting, which were heated at 50 °C for 5 min. Lysates were stored at −20 °C for short-term storage or −80 °C for long-term storage.

Proteins were resolved by SDS-PAGE and transferred onto nitrocellulose membranes. Membranes were blocked for 15 min in Tris-buffered saline (TBS) containing 0.05% Tween 20 (Thermo Scientific, J20605.AP; TBS-T) and 3% nonfat dry milk (Bio-Rad, 1706404). For ATG9A, SERINC1, and SERINC3 immunoblotting, the blocking buffer consisted of PBS containing 0.1% Tween 20 (PBS-T) and 3% nonfat dry milk. Membranes were incubated overnight at 4 °C with primary antibodies diluted in the corresponding blocking buffer, with gentle agitation. Membranes were then washed three times for 20 min each in TBS-T or PBS-T (for ATG9A, SERINC1, SERINC3) and incubated with HRP-conjugated secondary antibodies diluted in the corresponding blocking buffer for 2 h at room temperature with gentle agitation. Following three washes of 5 min each in the corresponding wash buffer, immunoreactive bands were detected by chemiluminescence using Clarity Western ECL Substrate (Bio-Rad, 1705061) or SuperSignal West Femto Maximum Sensitivity Substrate (Thermo Scientific, 34095). Immunoblots were quantified using the Gel Analyzer in Fiji software version 2.16.0/1.54r (https://imagej.net/software/fiji/).^88^

### Cell culture, transfection, and treatments

HeLa and H4 cells were cultured in Dulbecco’s modified Eagle’s medium (DMEM) supplemented with 2 mM L-glutamine (Quality Biological, 112-319-101), 10% fetal bovine serum (FBS), 100 IU/mL penicillin, and 100 μg/mL streptomycin at 37 °C in an atmosphere containing 5% CO₂. For starvation experiments, cells were incubated in Earle’s balanced salt solution (1× EBSS; Gibco, 24010-043) for 2 h. For bafilomycin A1 treatment, cells were incubated with 100 nM bafilomycin A1 (Sigma-Aldrich, B1793) for 2 h. Cells were transfected with plasmids using Lipofectamine 2000 (Invitrogen, 11668019) in Opti-MEM (Gibco, 31985-070) according to the manufacturer’s protocol and processed 24 h after transfection. For siRNA-mediated KD, cells were transfected using Lipofectamine RNAiMAX (Invitrogen, 13778150) according to the manufacturer’s protocol. The following small interfering RNAs (siRNAs) were obtained from Horizon/Dharmacon: ON-TARGETplus Non-targeting Control Pool (D-001810-10-05); ON-TARGETplus Human ATG2A siRNA SMARTpool (L-026591-02-0005); ON-TARGETplus Human ATG2B siRNA SMARTpool (L-016822-02-0005); ON-TARGETplus Human ATG9A siRNA SMARTpool (L-014294-01-0005); ON-TARGETplus Human AP4E1 siRNA SMARTpool (L-021474-00-0005); ON-TARGETplus Human DAGLB siRNA SMARTpool (L-016837-01-0005); ON-TARGETplus Human AGTRAP (ATRAP) siRNA (L-015374-00-0005); ON-TARGETplus Human SERINC1 siRNA SMARTpool (L-010725-02-0005); and ON-TARGETplus Human SERINC3 siRNA SMARTpool (L-010568-00-0005). Cells subjected to ATG9A, ATG2A, ATG2B, or ATRAP KD were processed 72 h after transfection. For KD of AP-4 ε, DAGLB, SERINC1, or SERINC3, cells underwent two rounds of siRNA transfection. Cells were replated 72 h after the initial transfection, transfected again 24 h after replating, and processed 168 h after the initial transfection.

### Recombinant DNA

Plasmids encoding pEGFP-N1-ATG9B, pEGFP-N1-ATG9A,^49^ LAMP1-BFP,^89^ and EBFP2-N1 (Addgene plasmid #54595; deposited by Michael Davidson) were previously described. pMXsIP GFP-VMP1 was obtained from Addgene (plasmid #117417; deposited by Noboru Mizushima). A plasmid encoding DsRed-Mito was purchased from Clontech. GFP-TPD54 was a gift from Tamas Balla (NICHD). pEGFP-N1-SERINC3 and pEGFP-N1-SERINC5 were gifts from Massimo Pizzato (University of Trento). The following plasmids were generated for this study by subcloning PCR-amplified complementary DNAs (cDNAs) into pEGFP-C1 or pEGFP-N1 (Clontech) using the indicated restriction sites: pEGFP-N1-ATRAP (EcoRI and BamHI); pEGFP-C1-EMC6 (EcoRI and BamHI); pEGFP-N1-DAGLB (BamHI and XhoI); pEGFP-N1-SERINC1 (EcoRI and BamHI); pEGFP-N1-SERINC2 (EcoRI and XhoI); and pEGFP-N1-SERINC4 (EcoRI and XhoI). DAGLB cDNA was also subcloned into EBFP2-N1 using the BamHI and XhoI restriction sites.

### Immunofluorescent staining

For immunofluorescence microscopy, cells were plated on 12-mm-diameter glass coverslips coated with 10 µg/mL human plasma fibronectin (Sigma-Aldrich, F2006) in PBS. Except for endogenous ATRAP staining, cells were fixed with 4% paraformaldehyde (prepared from a 32% stock solution in PBS; Electron Microscopy Sciences, 15714-S) for 15 min at room temperature, followed by incubation in prechilled methanol for 5 min at −20 °C, and then washed three times with PBS. Cells were permeabilized and blocked for 15 min at room temperature in PBS containing 0.1% saponin (Sigma-Aldrich, 47036-50G-F) and 1% bovine serum albumin (BSA; GoldBio, A-421-250). Primary and secondary antibodies were diluted in the same buffer. Cells were incubated with primary antibodies for 90 min, washed three times with PBS, and incubated with secondary antibodies in buffer containing DAPI (Thermo Fisher Scientific, D1306) for 90 min at room temperature, protected from light. Cells were then washed three times with PBS.

Endogenous ATRAP was stained according to Peng et al.^31^ Cells were fixed with 4% PFA for 15 min at room temperature, washed three times with PBS, and permeabilized and blocked for 30 min at room temperature in ATRAP blocking buffer (PBS containing 2.5% FBS, 0.1% Triton X-100, and 200 mM glycine). Samples were incubated with primary antibody diluted in ATRAP blocking buffer for 30 min, washed three times with PBS, and incubated with secondary antibody diluted in the same buffer for 30 min. Samples were then washed three times with PBS.

Coverslips were mounted on 1-mm-thick glass slides (Globe Scientific, 1304) using ProLong Gold Antifade Mountant (Invitrogen, P36934). Mounted slides were allowed to dry overnight at room temperature, protected from light, and subsequently stored at 4 °C long-term.

### Fluorescence microscopy

Fixed cells were imaged at room temperature by laser-scanning confocal microscopy using an LSM 780 or LSM 880 microscope (Carl Zeiss) equipped with a Plan-Apochromat 63×/1.40 NA Oil DIC M27 objective, or by structured illumination microscopy (SIM) using an ELYRA PS.1 microscope (Carl Zeiss) equipped with a Plan-Apochromat 63×/1.4 NA objective. For SIM, images were acquired at three excitation-grid orientations, with five phase shifts per orientation, for each z-plane. Images were reconstructed using the automatic settings of the SIM module in ZEN Black software (version 14.0.27.201). Calibration z-stacks of a multicolor fluorescent bead slide (Carl Zeiss, 1783-455) were acquired using the same acquisition settings and reconstructed using the same procedure. An affine transformation derived from the bead images was applied to the experimental images using the channel-alignment processing module to correct chromatic misregistration. For confocal imaging, laser power, detector gain, and pinhole settings were kept constant across samples being compared within each experiment. Images were processed using Fiji, including maximum intensity projections and adjustments to brightness and contrast.

### Correlative light and electron microscopy (CLEM)

HeLa cells were grown on fibronectin-coated, 25-mm-diameter gridded coverslips (Electron Microscopy Sciences, 72265-50) and transfected as described above. Cells were fixed for 10 min in a solution containing 4% formaldehyde, 150 mM NaCl, 5 mM EGTA, 5 mM glucose, 5 mM MgCl_2_, 10 mM PIPES (pH 6.8), and 0.1% freshly added EM-grade glutaraldehyde, using a protocol modified from Beach et al.^90^ The fixative was replaced with PBS. Differential interference contrast (DIC) images were acquired to map the positions of transfected cells relative to the coverslip grid, followed by structured illumination microscopy (SIM). After light microscopy, samples were fixed in 2.5% glutaraldehyde and 2% formaldehyde in 0.1 M cacodylate buffer (pH 7.4) containing 2 mM CaCl_2_ for 15 min at room temperature, followed by 45 min on ice. Coverslips were washed four times for 5 min each and postfixed for 1 h at 4 °C in 0.25% osmium tetroxide and 0.25% potassium ferrocyanide in the same cacodylate buffer. Samples were washed extensively with buffer, stained with 1% tannic acid for 1 h, and then stained with 2% uranyl acetate in 50 mM acetate buffer (pH 5.5) for 1 h. Samples were dehydrated through a graded ethanol series consisting of two incubations in 50% ethanol, two in 75% ethanol, and three in anhydrous 100% ethanol, and embedded in EMBed 812 epoxy resin (Electron Microscopy Sciences). Following resin polymerization for 60 h at 65 °C, glass coverslips were removed using hydrofluoric acid. Regions containing cells previously imaged by light microscopy were identified using the grid coordinates, excised, and remounted on aluminum pins. Serial ultrathin sections (60 nm thick) were cut parallel to the coverslip plane, collected on Formvar/carbon-coated slot grids (0.5 × 2 mm), and stained with lead citrate. Sections were imaged using an FEI Tecnai 20 transmission electron microscope operated at 120 kV. Images were recorded using an AMT NanoSprint camera and used for three-dimensional correlation with the fluorescence images.

### Transmission electron microscopy

TEM was performed using a protocol adapted from previously described methods.^91,92^ Twenty-nine-mm glass-bottom dishes with a 20-mm well and No. 1.5 cover glass (0.16–0.19 mm thick; Cellvis, D29-20-1.5-N) were coated with fibronectin. Cells were seeded at 70,000 cells per dish at least 48 h before fixation. Cells were fixed at room temperature for 15 min with gentle shaking in a solution containing 2% EM-grade glutaraldehyde (Electron Microscopy Sciences, 16300), 30 mM HEPES, 100 mM NaCl, and 2 mM CaCl_2_, adjusted to pH 7.4 with NaOH. The dishes were removed from the shaker, the fixative was replaced twice over 2 h, and the samples were incubated overnight in fresh fixative. Samples were washed twice for 5 min each in cacodylate-Ca^2+^ buffer (100 mM cacodylate, pH 7.4, and 2 mM Ca^2+^) and postfixed for 30 min in a freshly prepared mixture containing 0.25% OsO_4_ and 0.25% potassium ferrocyanide in the same buffer. Samples were washed three times for 5 min each in cacodylate-Ca^2+^ buffer, treated with 0.5% tannic acid (nominal molecular mass, 1,700) in the same buffer for 30 min, and washed again for 5 min. Samples were equilibrated in sodium acetate buffer (100 mM sodium acetate, pH 5.2) for 5 min, stained with 50 mM uranyl acetate in the same buffer for 30 min, and briefly washed in sodium acetate buffer. Samples were dehydrated through 50%, 75%, 95%, and 100% ethanol, with two 10-min incubations at each concentration.

The glass-bottom dishes were transferred to 1-oz polypropylene bottles and immersed overnight in 100% ethanol to soften the adhesive attaching the glass bottoms to the plastic dishes. The plastic portions were discarded, and the cell-bearing glass bottoms were retained in ethanol before transfer to 100% propylene oxide. Samples were infiltrated with Araldite 502 embedding resin (Electron Microscopy Sciences, 10900), initially in a mixture of two-thirds resin and one-third propylene oxide for several hours, followed by overnight incubation in undiluted resin on a rotator. Samples were transferred to fresh resin for vacuum embedding and polymerized at 70 °C for at least 24 h. The cover glass was removed by contact for 5 s with a brass block cooled with liquid nitrogen or dissolved by immersing the resin block in 47% hydrofluoric acid for 10 min.

Sections were cut at thicknesses of 40, 80, or 150 nm, collected on Formvar/carbon-coated, 300-mesh copper grids (Gilder; Electron Microscopy Sciences, G300-Cu), and stained with 1% lead citrate for 5 min. Sections were examined using a JEOL JEM-1400 transmission electron microscope operated at an accelerating voltage of 80 kV with the smallest available objective aperture. Digital images were acquired using an AMT BioSprint 29 camera at 6,000 × 8,000 pixels.

### CRISPR-Cas9 KO

ATG2A-B-KO, ATG7-KO,^49^ ATG9A-KO,^26^ BORCS7-KO^61^ HeLa cells, and H4 knock-in GFP-mCherry-LC3B (tLC3B)^63^ cells were previously described. DAGLB-KO, SERINC1-KO, SERINC3-KO, and SERINC1-3-KO HeLa cells were generated using CRISPR-Cas9-mediated genome editing.^93^ Two guide RNAs (gRNAs) per gene were designed using CRISPRdirect (https://crispr.dbcls.jp/), with NGG specified as the protospacer-adjacent motif (PAM), to target exons shared by all isoforms of DAGLB, SERINC1, or SERINC3.^94^ Guides were selected to minimize predicted off-target activity. The targeting sequences, written 5’ to 3’, were as follows: DAGLB, CGGGGATGGTACTCTTCGGC and TGGGAAGACCAAGTCGTCGC; SERINC1, TAAGTAAGACTAGTTGTATG and AAGAAGGGAACTCGAGATGT; and SERINC3, ATAAATGAGGCGAGTCACCG and TGAATCATGGGTAAATCGAA.

Each gRNA was cloned separately into pSpCas9(BB)-2A-GFP (PX458; Addgene plasmid #48138; deposited by Feng Zhang). For each single-gene KO, HeLa cells were cotransfected with the two plasmids targeting the gene of interest. At 24 h after transfection, GFP-positive cells were isolated into 96-well plates by fluorescence-activated cell sorting (FACS), and single-cell clones were expanded. Loss of DAGLB protein expression was confirmed by immunoblotting and immunofluorescence microscopy. Genomic edits in SERINC1- and SERINC3-targeted clones were assessed by sequencing genomic DNA. The SERINC1-3-KO line was generated by cotransfecting SERINC1-KO clone #8 with guides targeting SERINC3.

### Genomic DNA sequencing of KO lines

Genomic DNA (gDNA) was extracted from WT HeLa cells and expanded single-cell-derived KO clones using the KAPA HotStart Mouse Genotyping Kit (Roche, KK7352) according to the manufacturer’s protocol. Genomic regions encompassing the guide RNA (gRNA) target sites were amplified by PCR. The two gRNAs targeting *SERINC1* recognized sequences less than 100 bp apart within exon 5; therefore, a single primer pair flanking both target sites was used (forward, 5′-GCTGCAGCAATTGCAATTATTATTGGGGCATTCTTCATTCC-3′; reverse, 5′-GAATTGTATCACTGTGTGTTTATCTATTCCTAGCAATCCTCTTCCC-3′). The gRNAs targeting *SERINC3* recognized sequences in exons 2 and 5, which were amplified separately using the following primer pairs: exon 2, forward, 5′-GGTAGTGTTGAGTGCTCATTTAATACAGCAGAGTCTGAG-3′, and reverse, 5′-CTAATGTAAAGATGGAGTCTCAATATGCTGCCTAGACTGGTCTTG-3′; exon 5, forward, 5′-GGACTAATGTCCTCATATTTCTGTGTTTTGACCACACCCCC-3′, and reverse, 5′-CTATCTCTGTCTTAACCTACTTCCTAAGCATGGCATCAGGTG-3′.

PCR products were cloned into the pCR-Blunt II-TOPO vector using the Zero Blunt TOPO PCR Cloning Kit (Invitrogen, 450245), according to the manufacturer’s protocol. The resulting constructs were used to transform NEB 5-alpha competent *E. coli* (New England Biolabs, C2987H), and at least four colonies per condition were cultured individually. Plasmid DNA was purified from each culture and subjected to Sanger sequencing using the corresponding amplification primers. Sequences were compared with the WT reference sequences to characterize mutations at the targeted sites and determine whether WT sequences were present among the sequenced inserts.

### Endogenous SERINC1 and SERINC3 tagging

The following nucleofection mixture was prepared for inserting mClover3 at the *C*-terminus of SERINC1: 70 pmol (1 µg) crRNA (ACTGAGTGAGACTTCTAGCAT), 64 pmol Lb Cas12a nuclease (Integrated DNA Technologies (IDT) DNA, 10007922), and 2 µg pUC57 HR template. For targeting the *C*-terminus of SERINC3: 65 pmol (2.1 µg) sgRNA (GGTTCAGCTGAAGTCCCGAC), 61 pmol TrueCut Cas9 nuclease (Invitrogen, A36496), and 2 µg pUC57 HR template. WT HeLa cells were nucleofected using the Lonza Nucleofection SE Cell Line preset program CN-114. After nucleofection, the cells were cultured for 24 h at 32 °C with 1 µM HDRv2 enhancer (IDT DNA, 10029790). On day five after nucleofection, single cells were sorted into a 96-well plate for high FITC channel fluorescence using a BD FACSMelody Cell Sorter and transitioned back to 37 °C. After expansion, genomic DNA was amplified with NEB LongAmp PCR for KI and non-KI alleles and sequenced with the following primers for SERINC1: F1-TATCCAGAGGTCACATTCAGTTCC, F3-GGTCACATTCAGTTCCTCTTCTGT, R2-TTAGTACCGACACCTCCATCCA; SERINC3: F1-TCAGAGCATTCTGGTTCCCGTA, F2-AAGTTTCAGGGAGGCTATCTCA, R1-CCGCTGAAGAGTTTAAGCACAA; mClover3: TGTGGCGGATCTTGAAGTTAG.

Droplet digital PCR was used to confirm mClover3 copy number and the absence of plasmid integration. The *RPP30* or *AP3B1* reference copy number was set at three. mClover3: ddF3-GGCACAAGCTGGAGTACAA, FAM-/56-FAM/TATCACGGC/ZEN/CGACAAGCAGAAGAA/3IABkFQ/, ddR3-TGTGGCGGATCTTGAAGTTAG; RPP30: FWD-GGCCATCAGAAGGAGATGAAG, Probe-/5HEX/AGAAAGCCA/ZEN/AGTGTGAGGGCTGAA/3IABkFQ/, REV-AAGGGAGTGCTGACAGAGA; AP3B1: FWD-GGCATATTTACTTAAAGCTCCACTC, Probe-/5HEX/TCAGAGACC/ZEN/GTACAAGATTTATTAGGCAGC/3IABkFQ/, REV-GCTTACCCAGTACATATTAAATCTCG; AmpR: FWD-TTTCCGTGTCGCCCTTATTCC, Probe-/56-FAM/TGGGTGAGC/ZEN/AAAAACAGGAAGGC/3IABkFQ/, REV-ATGTAACCCACTCGTGCACCC. Amplicon sequencing of the SERINC1 and SERINC3 products confirmed one KI-allele.

### Flow cytometric analysis of autophagic flux

To assess autophagic flux, H4 neuroglioma cells stably expressing a tandem GFP-mCherry-LC3B reporter fused to the N-terminus (H4-tLC3B) were used as previously reported.^63^ For chemical inhibition of autophagy, cells were treated with 100 nM bafilomycin A1 for 2 h. For RNAi experiments, cells were transfected with siRNAs targeting SERINC1, SERINC3, combined SERINC1 and SERINC3, or DAGLB for 168 h, or targeting ATRAP for 72 h, along with corresponding non-targeting control siRNAs. For transient overexpression, cells were transfected with plasmid DNA for 24 h. Following these treatments, cells were harvested by trypsinization, neutralized with complete DMEM, and collected by centrifugation at 0.2 × g for 4 min. The resulting cell pellets were resuspended in 200 µL of 4% PFA and incubated for 10 min at room temperature in the dark. Fixed cells were washed twice with 1 mL of PBS and resuspended in 300 µL of PBS containing 2% BSA. Samples were subjected to flow cytometry on a BD Symphony A5 or BD LSR Fortessa flow cytometer controlled by BD FACSDiva software version 8.0 and analyzed using FlowJo version 10.10. The ratio of the mean GFP to mean mCherry fluorescence for gated cells was quantified to determine autophagic flux.

### Quantification and statistics

To quantify ATG9A, LC3B, and SQSTM1 punctum fluorescence in ATG9A-KD cells relative to control-KD cells (Fig. 2c), z-stacks were acquired and maximum-intensity projections (MIPs) were generated for each sample. A region of interest (ROI) encompassing each cell was drawn using the selection brush tool. Images were thresholded to identify puncta within each cell ROI, and the mean punctum fluorescence intensity per cell was measured. Cell-level measurements were averaged for each condition within each independent experiment using Microsoft Excel. Values for ATG9A-KD cells were expressed as a percentage of the corresponding control-KD values. Data from three independent experiments were plotted as the mean ± standard deviation (SD) using GraphPad Prism. Statistical significance was assessed using unpaired, two-tailed t-tests with Welch’s correction relative to 100%.

To quantify the fraction of ATG9A-GFP, SERINC1-GFP, SERINC3-GFP, DAGLB-GFP, or ATRAP-GFP fluorescence associated with LC3B-positive aberrant PAS in ATG2A-B-KO cells following AP-4 ε KD (Fig. 4d) or ATG9A KD (Fig. 4h), MIPs were generated from acquired z-stacks. An ROI encompassing each cell was drawn using the selection brush tool. The LC3B channel was thresholded to generate a mask defining LC3B-positive regions within each cell. This mask was applied to the corresponding GFP channel, and integrated fluorescence intensity was measured within both the LC3B-positive regions and the whole-cell ROI. For each cell, the percentage of GFP fluorescence associated with LC3B was calculated in Excel as the integrated intensity within the LC3B mask divided by the whole-cell integrated intensity, multiplied by 100. Data from three independent experiments were displayed as SuperPlots^95^ with the mean ± SD in GraphPad Prism. Statistical significance was assessed using unpaired, two-tailed t-tests with Welch’s correction.

To quantify LC3B punctum number and size per cell (Figs. 5d,f, 6e,f, and 7b,c), z-stacks were acquired, processed to reduce background, and converted to MIPs. The LC3B channel was isolated and thresholded, and cell ROIs were drawn on the MIPs using the selection brush tool and stored in the ROI Manager. Punctum number and projected area were measured within each cell ROI using Analyze Particles. For Fig. 5d,f, cell-level punctum counts were averaged within each condition and normalized to the corresponding WT value in Excel. Data from three independent experiments were plotted as the mean ± SD in GraphPad Prism. For Figs. 6e,f and 7b,c, punctum counts and mean punctum areas per cell from three independent experiments were displayed as SuperPlots with the mean ± SD. Statistical significance was assessed using unpaired, two-tailed t-tests.

To quantify LC3B-II abundance by immunoblotting (Fig. g-j), blots were imaged using a Bio-Rad imaging system and analyzed in Fiji using the gel-analysis tools. Lane intensity profiles were generated, and the area of each LC3B-II peak was measured. Measurements were normalized to the corresponding loading-control signal and then to untreated WT cells using Excel. Data from three to seven independent experiments were plotted as the mean ± SD in GraphPad Prism. Statistical significance was assessed using paired t-tests.

To quantify the GFP:mCherry fluorescence ratio in H4-tLC3B cells (6b,c), mean GFP and mCherry fluorescence intensities were determined for each gated sample using BD FACSDiva software, version 8.0. The ratio of mean GFP fluorescence to mean mCherry fluorescence was then calculated for each sample. For Fig. 6b, values from three or four independent experiments were normalized to untreated H4-tLC3B cells and displayed as SuperPlots with the mean ± SD in GraphPad Prism. Statistical significance was assessed using paired, two-tailed t-tests. For Fig. 6c, GFP:mCherry ratios were calculated separately for the BFP-negative and BFP-positive subpopulations of BFP-transfected samples and the DAGLB-BFP-negative and DAGLB-BFP-positive subpopulations of DAGLB-BFP-transfected samples. Data from two independent experiments were displayed as SuperPlots with the mean. Statistical significance was assessed using unpaired, two-tailed t-tests.

To quantify the percentages of LC3B puncta overlapping or not overlapping LAMP1-positive puncta in WT and SERINC1-3-KO HeLa cells (Fig. 7f), cell ROIs were drawn using the selection brush tool, and the LC3B channel was processed as described above. Local fluorescence maxima corresponding to LC3B puncta were identified using Find Maxima. The LAMP1 channel was thresholded to generate a mask, and the numbers of LC3B maxima falling inside and outside this mask were determined for each cell. For each cell, the percentage of LAMP1-associated puncta was calculated in Excel as the number of maxima within the LAMP1 mask divided by the total number of LC3B maxima, multiplied by 100. Mean percentages from three independent experiments were plotted as the mean ± SD in GraphPad Prism. Statistical significance was assessed using unpaired, two-tailed t-tests.

Multiple independent experiments were performed, with the numbers of independent experiments and technical replicates specified in the figure legends. No statistical methods were used to predetermine sample sizes. Data collection and analysis were not performed blinded to experimental conditions, and data collection was not randomized. Data distributions were assumed to be normal, but this assumption was not formally tested.

## Data availability

Reagents and data reported in this study are available upon request to the last author, Juan S. Bonifacino.

## Acknowledgements

We thank Massimo Pizzato for pEGFP-N1-SERINC3 and pEGFP-N1-SERINC5, Tamas Balla for GFP-TPD54, Noboru Mizushima for pMXsIP GFP-VMP1, Michael Davidson for EBFP2-N1, Feng Zhang for pX458, Kaari Linask and Jizhong Zou at the NHLBI iPS and Genome Engineering Core, and María López-Ocasio and Pradeep Dagur at the NHLBI Flow Cytometry Core for cell sorting and flow cytometry analysis. We also thank Raffaella De Pace, Rafael Mattera, Ganesh Shelke, and Xiaolin Zhu for advice and technical assistance. Figure graphics were created using BioRender. This work was supported by the Intramural Program of the NICHD (ZIA HD001607).

## Author contributions

A.E.G., Z.R., C.D.W., and J.S.B. designed the study. A.E.G. and Z.R. performed most of the experiments. M.J. and C.D.W. did CLEM. J.H. and T.T. did TEM. A.E.G. and J.S.B. wrote the original draft of the manuscript. All authors reviewed and edited the manuscript prior to submission.

---

**Extended Data Table 1:** Reported AP-4 cargo proteins. Abbreviations: co-IP, coimmunoprecipitation; IF, immunofluorescence-based localization analysis; ITC, isothermal titration calorimetry; SPR, surface plasmon resonance; TAP, tandem affinity purification; Y2H, yeast two-hybrid.

| Reported AP-4 cargo | Validation method | References |
|---|---|---|
| ApoER2 | CO-IP, IF, Y2H | 47 |
| APP | IF, ITC, Y2H | 40, 42, 43 |
| ATG9A | CO-IP, IF, TAP, Y2H | 26-29 |
| ATRAP | CO-IP, IF | 31 |
| DAGLB | CO-IP, IF | 45 |
| δ2R | CO-IP, IF, Y2H | 38, 39 |
| LDLR | IF, SPR | 37, 39 |
| GluA1, GluA2 | CO-IP, IF, Indirect via TARP | 27, 39 |
| SERINC1 | CO-IP, IF | 28 |
| SERINC3 | CO-IP, IF | 28 |
| Sortilin | IF | 46 |
| TARP γ-3 | CO-IP, IF | 39 |

**Extended Data Fig. 1:**
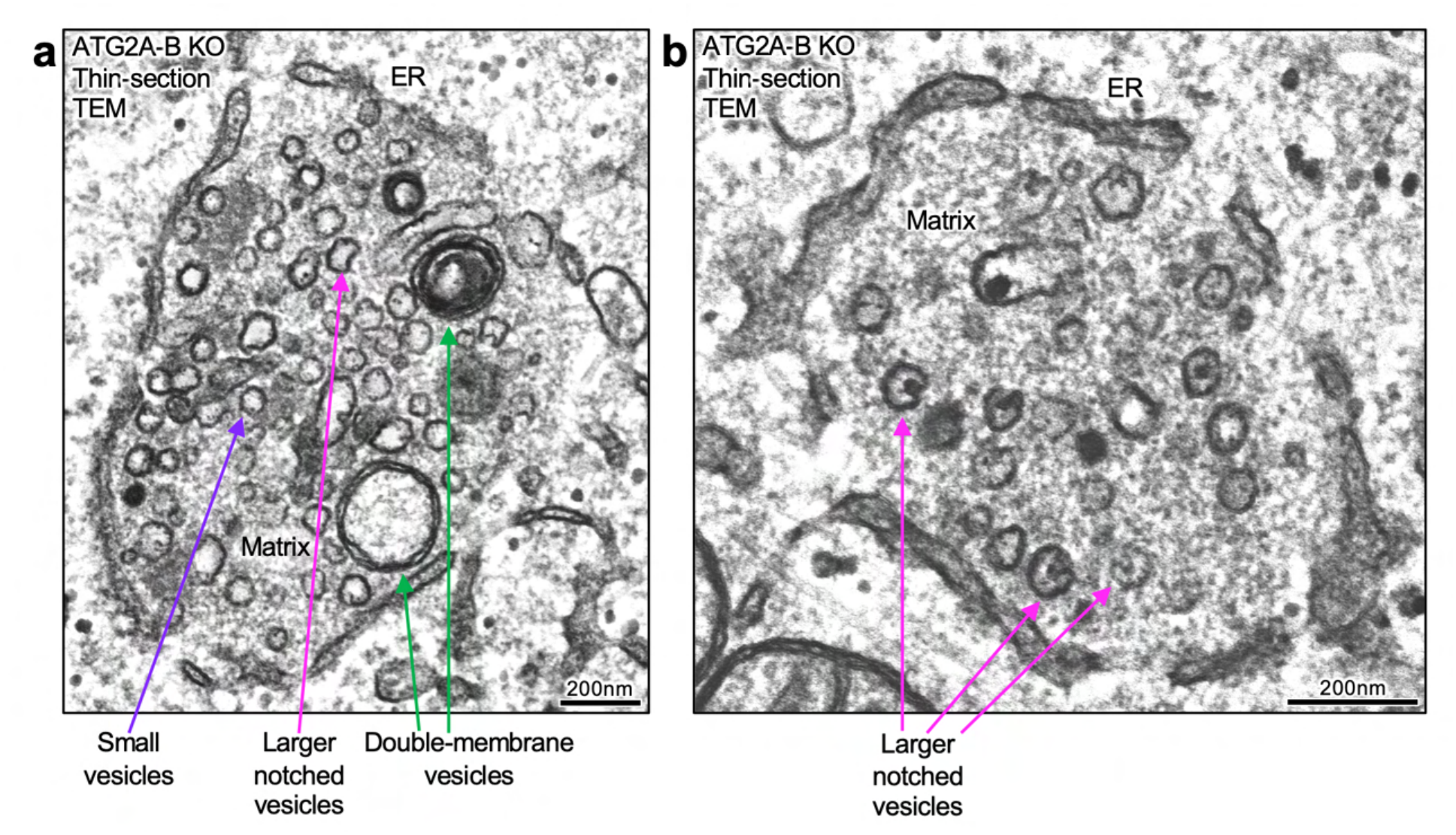
Aberrant PAS ultrastructure in ATG2A-B-deficient cells. **a,b**, TEM of 40-nm sections of ATG2A-B-KO HeLa cells. Scale bars represent 200 nm. Arrows denote small vesicles (purple), larger notched vesicles (magenta), and double-membrane vesicles (green). ER, endoplasmic reticulum.

**Extended Data Fig. 2:**
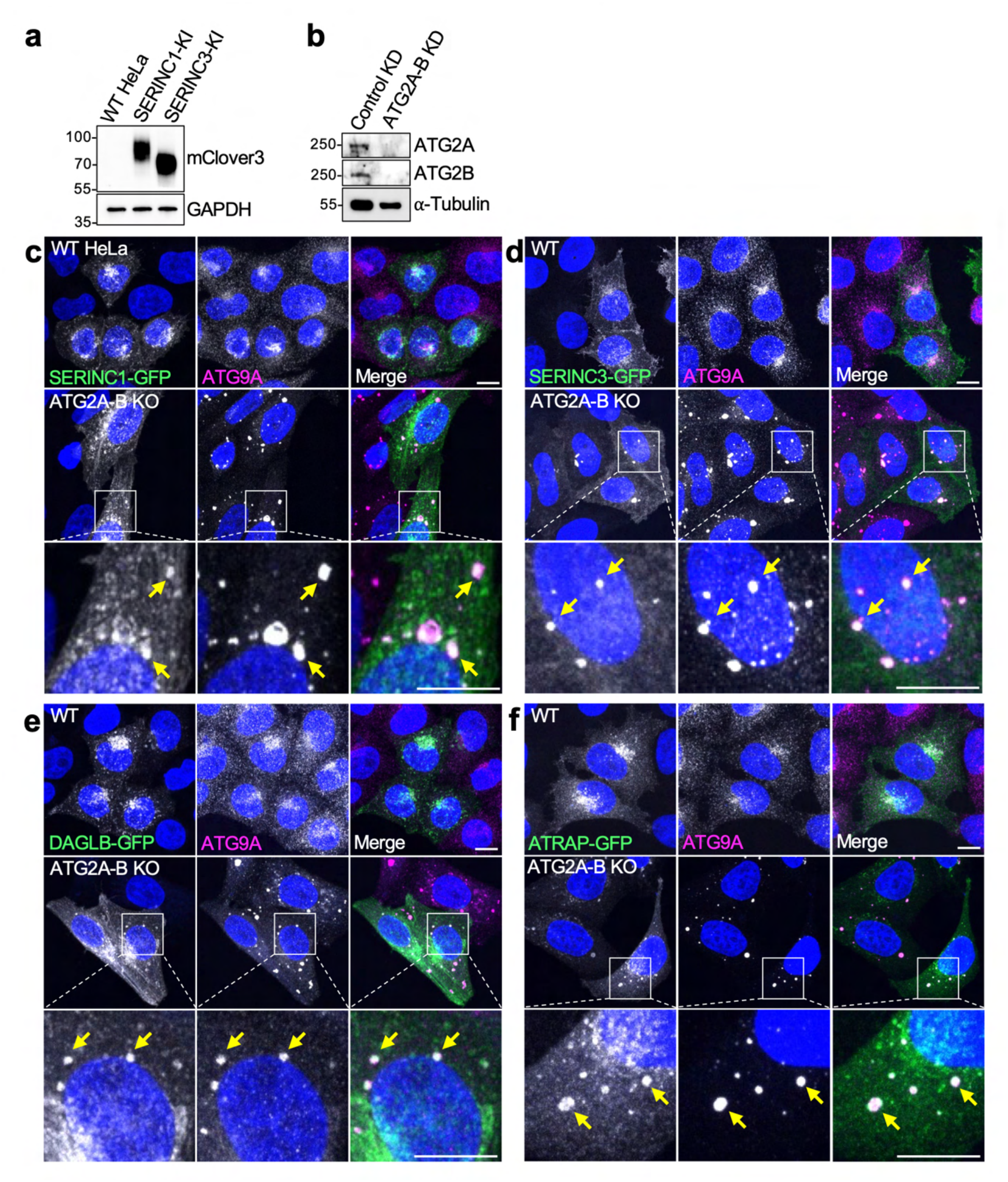
GFP-tagged SERINC1, SERINC3, DAGLB, and ATRAP accumulate at aberrant PAS in ATG2A-B-deficient cells. **a**, SDS-PAGE and immunoblot analysis of WT, SERINC1-mClover3-KI, and SERINC3-mClover3-KI HeLa cells using antibodies to GFP to detect the mClover3-tagged proteins and to GAPDH as a loading control. **b**, SDS-PAGE and immunoblot analysis of WT HeLa cells treated with control siRNAs or siRNAs targeting both ATG2A and ATG2B, using antibodies to endogenous ATG2A, ATG2B, and α-tubulin (loading control). In panels a and b, the positions of molecular mass markers (in kDa) are indicated on the left. **c-f**, WT and ATG2A-B-KO HeLa cells transiently expressing SERINC1-GFP (c), SERINC3-GFP (d), DAGLB-GFP (e), or ATRAP-GFP (f) (green) were fixed, permeabilized, and immunostained for endogenous ATG9A (magenta). Nuclei were stained with DAPI (blue), images were acquired by confocal fluorescence microscopy, and the bottom row shows magnified views of the boxed regions in the corresponding overview images. Scale bars represent 10 μm. Yellow arrows indicate protein accumulation at aberrant PAS. Colors refer to the merged images; individual protein channels are shown in grayscale.

**Extended Data Fig. 3:**
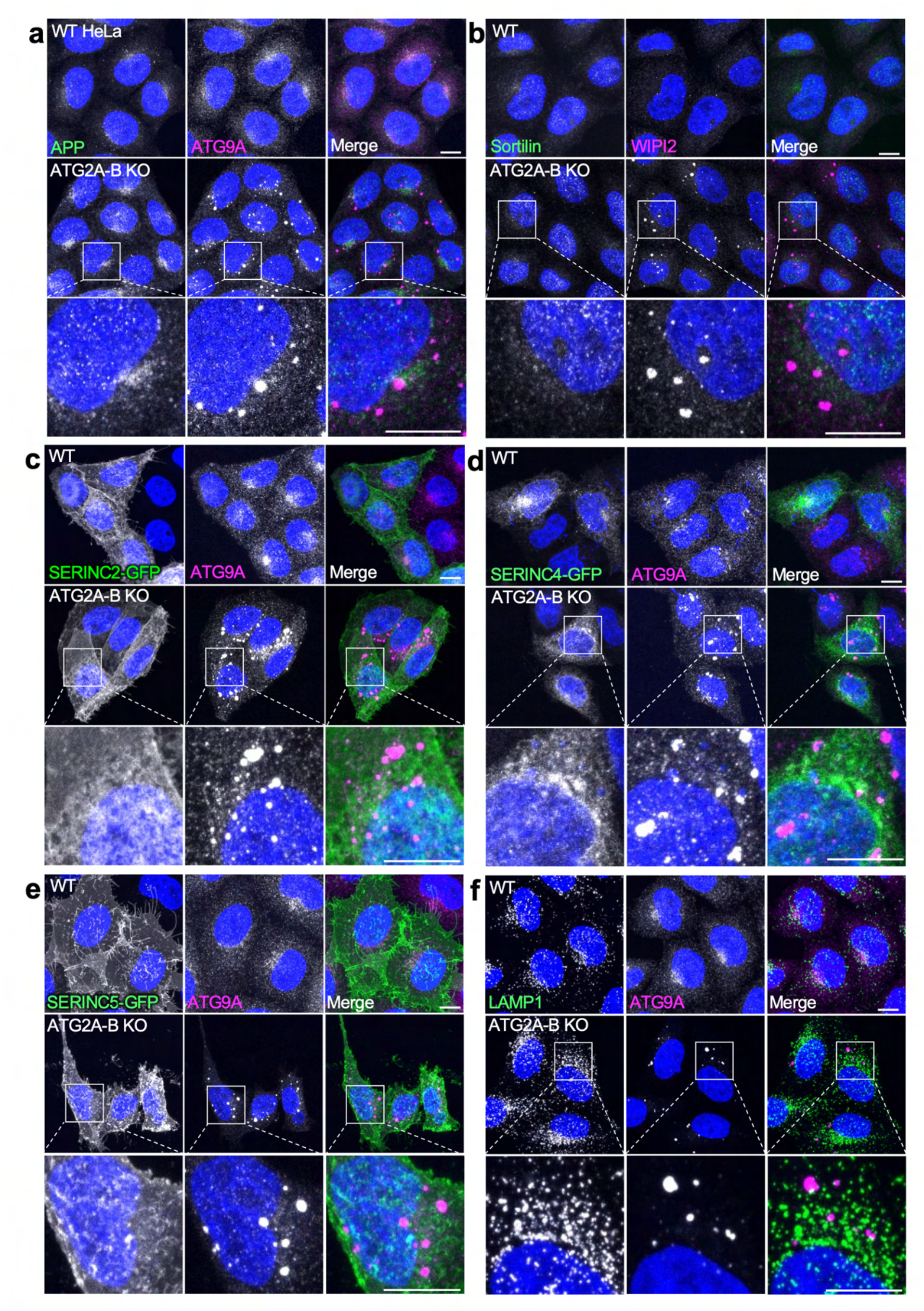
APP, sortilin, SERINC2, SERINC4, SERINC5, and LAMP1 do not accumulate at aberrant PAS in ATG2A-B-deficient cells. **a,b**, WT and ATG2A-B-KO HeLa cells were fixed, permeabilized, and immunostained for endogenous amyloid precursor protein (APP; green) and ATG9A (magenta) (a), or sortilin (green) and WIPI2 (magenta) (b). **c-e**, WT and ATG2A-B-KO HeLa cells transiently expressing SERINC2-GFP (c), SERINC4-GFP (d), or SERINC5-GFP (e) (green) were fixed, permeabilized, and immunostained for endogenous ATG9A (magenta). **f**, WT and ATG2A-B-KO HeLa cells were fixed, permeabilized, and immunostained for endogenous LAMP1 (green) and ATG9A (magenta). In all panels, nuclei were stained with DAPI (blue), images were acquired by confocal fluorescence microscopy, and the bottom row shows magnified views of the boxed regions in the corresponding overview images. Scale bars represent 10 μm. Colors refer to the merged images; individual protein channels are shown in grayscale.

**Extended Data Fig. 4:**
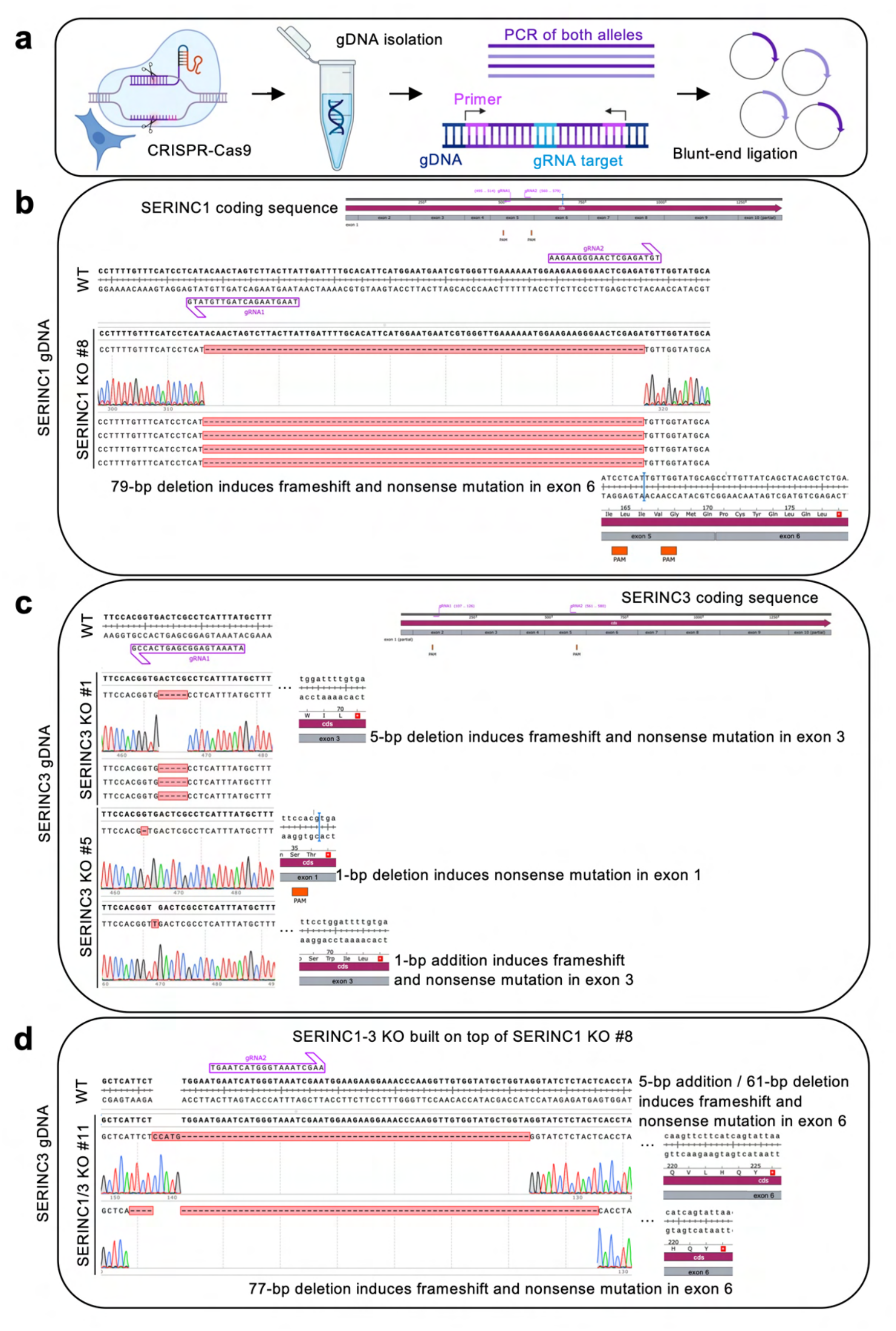
Genomic validation of SERINC1-KO, SERINC3-KO, and SERINC1-3-KO HeLa cell lines. **a**, Schematic of KO validation. The *SERINC1* and/or *SERINC3* genes were targeted for KO using the CRISPR-Cas9 system in HeLa cells. Genomic DNA (gDNA) was extracted, the targeted regions were amplified by PCR using primers flanking the guide RNA (gRNA) target sequences, and blunt-end PCR products were directly ligated into the Zero Blunt TOPO vector for sequencing. **b**, Sequence validation of the targeted *SERINC1* locus in SERINC1-KO clone #8. **c**, Sequence validation of the targeted *SERINC3* locus in SERINC3-KO clones #1 and #5. d, Sequence validation of the targeted *SERINC3* locus in SERINC1-3-KO clone #11, generated from SERINC1-KO clone #8. Schematic gene structures, sequence alignments, and sequencing chromatograms show the indicated insertions and deletions and their predicted effects on the coding sequence.

